# Syn-R-bodies: hijacking a bacterial pH-responsive polymer as a modular platform for the delivery of biological therapeutics

**DOI:** 10.64898/2026.12.23.776087

**Authors:** Thomas Y. Tao, Kiavash Garakani, Devin T. King-Roberts, Krista V. Longo, Lars E.P. Dietrich, Virginia W. Cornish

**Author notes:** These authors contributed equally to this work (Thomas Y. Tao, Kiavash Garakani, Devin T. King-Roberts).

## Abstract

Delivery of large biomolecules to the cytosol is limited by inefficient endosomal escape. One process Nature uses to deliver proteins into the cytoplasm is R-bodies, which are thought to escape phagolysosomes to release associated toxins by reversibly changing from a ∼0.5-micrometer cylinder to a rigid ∼6-micrometer needle-like structure. Here, we develop synthetic R-bodies (Syn-R-bodies) using genetic code expansion and bioorthogonal click chemistry to convert R-bodies into a modular, programmable platform for introducing targeting moieties and therapeutic payloads to deliver biomolecules to the cytoplasm of targeted cells. First, we introduce bioorthogonal click handles into a tunable subset of R-body monomers using genetic code expansion. Then, post-assembly installation of a bifunctional conjugation arm with competitive reactivities functionalizes Syn-R-bodies with both receptor-targeting ligands and diverse payloads, demonstrating the modularity of the system. By SEM, confocal microscopy, and flow cytometry, modified Syn-R-bodies retain their characteristic reversible, pH-triggered contractile-extensile transition and exhibit morphologies comparable to unmodified R-body polymers. Using receptor targeting to the cation-independent mannose 6-phosphate receptor (CI-MPR) or transferrin receptor (TfR), Syn-R-bodies enable productive receptor-mediated uptake and access to the cytosol. Together, Syn-R-bodies provide a modular, mechanically actuated platform for cytosolic delivery of biomolecules that addresses a core limitation of non-viral drug delivery.

## Introduction

An efficient delivery system for large biomolecular payloads, including nucleic acids and proteins, to the cytosolic space of specific cells is a therapeutic aspiration of modern pharmacology. To this end, there have been major advances in the use of viral vectors and lipid nanoparticles to house and deliver therapeutic payloads (*1–4*). Simultaneously, chemistry has been developed to improve RNA stability (*5*, *6*), and CRISPR/Cas nucleases have been engineered as base and prime editors for precision genome editing (*7–9*), broadening the space of useful payloads to be delivered. As a result of advances in the fundamental understanding of biological mechanisms and corresponding technological advances, *ex vivo* engineered immune cells have demonstrated therapeutic potential in cancer and autoimmunity and are FDA-approved for treating leukemia and lymphoma (*10–14*). Endogenous cells have been transiently reprogrammed to treat a range of pathologies from cardiac fibrosis to CNS injury, autoimmunity, and cancer, establishing a powerful proof of concept for *ad hoc* cell engineering in both preclinical models and early clinical trials (*15*, *16*).

Despite the promise of cell engineering, current clinical-stage delivery systems remain inadequate and limit therapeutic applications. Viral vectors such as adeno-associated virus, adenovirus, and lentivirus offer high gene transfer efficiency but are limited by payload size, immunogenicity, risk of insertional mutagenesis, and manufacturing complexity (*1*, *2*, *17*, *18*). Non-viral systems, such as lipid nanoparticles (LNPs), offer safe and more flexible platforms and have enabled the first demonstrations of *in situ* engineering (*3*, *4*, *6*, *19*). However, LNPs typically deliver cargo from fewer than 10 % of endocytosed particles because of a bottleneck in endosomal escape, leaving most cells unmodified (*20–26*). This persistent limitation prevents efficient, precise cell reprogramming and underscores the need for novel delivery modalities that achieve more effective cytosolic access (*27*, *28*).

One process Nature uses to deliver functional payloads into the cytoplasm of cells, the R-body, has been proposed but has not yet been co-opted for the delivery of macromolecular therapeutics (*29*, *30*). R-bodies are extendable protein polymers first characterized in *Caedibacter taeniospiralis*, an obligate endosymbiotic bacterium residing in paramecia (*31–33*). Their *reb* genes (*rebA*, *rebB*, *rebC, rebD*) encode ∼10 kDa proteins (*34–37*) that assemble into a tightly coiled, insoluble hollow cylindrical ribbon (*38*, *39*). At neutral pH, these ribbons are compact (∼0.5 µm in diameter), but acidic environments, such as the late endosome and lysosome, trigger a dramatic conformational change that extends them into a rigid needle-like tube ∼6 µm in length (*31*, *35*, *40*). Subsequent work showed that pathogenicity derives not from the R-body itself but from R-body-associated toxins, which are found across a wide range of Gram-negative bacteria, particularly *Gammaproteobacteria* (*37*, *41–44*) — the R-body and its intrinsic ability to extend are not sufficient for pathogenicity. These observations led to the long-standing hypothesis that R-bodies deliver a membrane-impermeable toxin into the cytosol, released upon extension in the acidic compartments of phagocytic host cells (*45–47*). How the toxins associate with R-bodies remains unknown.

Synthetic R-bodies (Syn-R-bodies), by contrast, are designed here for covalent conjugation to a targeting moiety and therapeutic cargos by two advances in chemical biology: genetic code expansion (GCE) and bioorthogonal chemistry (**Figure 1D**). This design is intended to deliver large, membrane-impermeable therapeutic biomolecules into the cytoplasm of targeted cells. We hypothesize that Syn-R-bodies will be taken up into an acidic endolysosomal environment, which is expected to trigger mechanical actuation of the Syn-R-body, extending it into a stiff micrometer-scale tube (*30*, *40*). This rapid extension should disrupt the endolysosomal membrane and release the payload into the cytosol (*30*), a mechanism distinct from previously developed delivery strategies, including engineered injection systems and fusion-associated small transmembrane (FAST) proteolipid vehicles (PLV) that access the cytosol directly from the extracellular space (*48–51*). This approach leverages a naturally evolved mechanical membrane-disruption mechanism to bypass the central barrier limiting non-viral gene delivery (*25*, *27*), offering a route for efficient endosomal escape of therapeutic payloads (**Figure 1A**). Here, we functionalized Syn-R-bodies via genetic fusion or post-assembly click chemistry with small molecules, peptides, and small protein targeting moieties (EndoTags), enabling highly efficient uptake into and escape from endolysosomes to the cytosol. Together, these results demonstrated a modular Syn-R-body platform for efficient drug delivery into the cytosol of targeted cells (**Figure 1B**).

**Figure 1.**
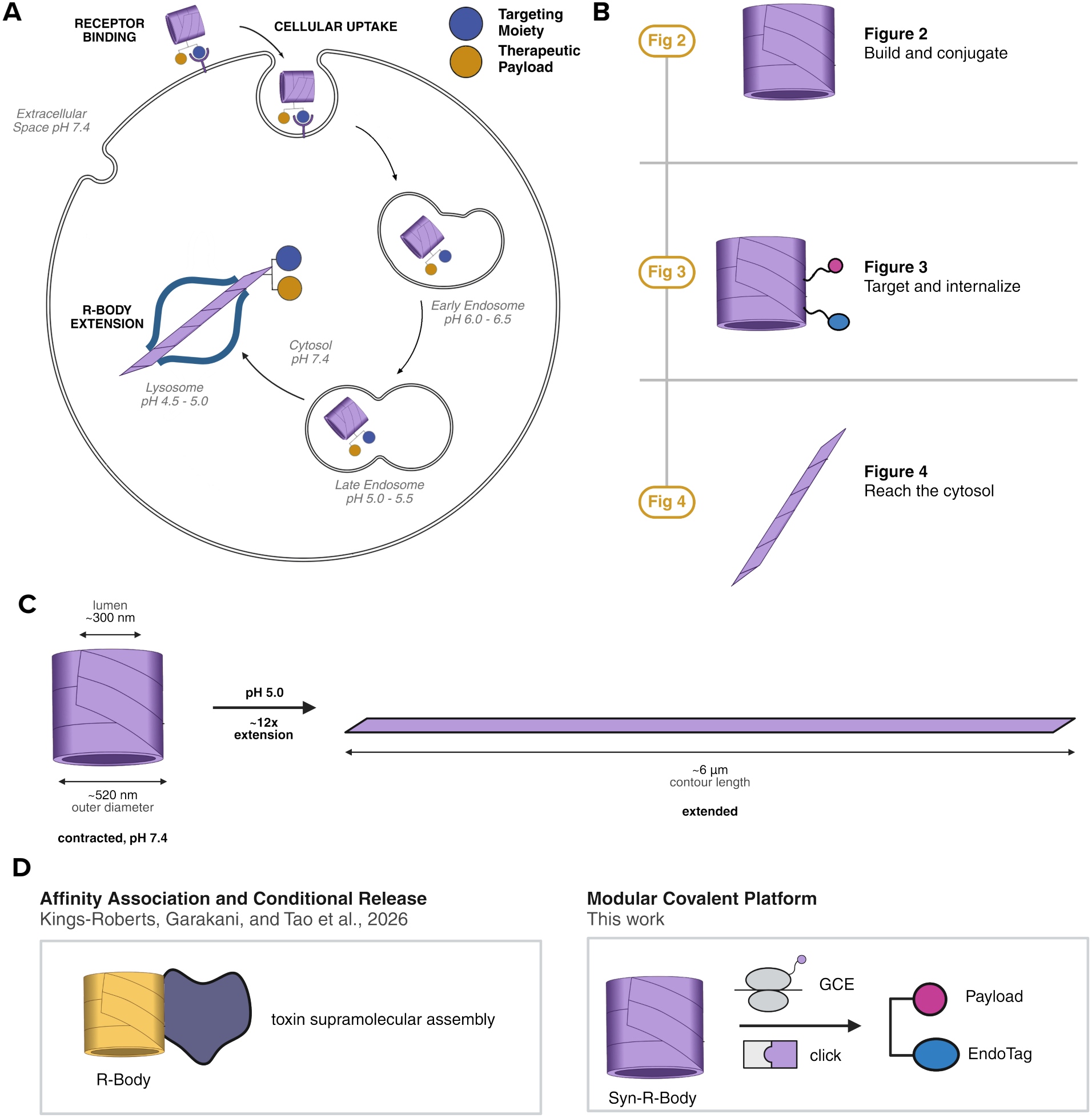
A pH-triggered protein polymer for receptor-targeted cytosolic delivery. **(A)** A Syn-R-body carrying a receptor ligand (blue) and a payload (gold) binds its receptor at the plasma membrane and is internalized. As the compartment acidifies from the extracellular pH 7.4 through the endolysosomal range, the R-body is expected to convert from its contracted (cylinder) to its extended (needle) form, disrupting the limiting membrane. **(B)** Figures 2–4 establish the design and synthesis of the Syn-R-bodies, ligand-dependent binding and recycling, and cytosolic access, respectively. **(C)** Dimensions of contracted Syn-R-bodies (∼520 nm) at pH 7.4 and extended Syn-R-bodies (∼6 µm) at pH 5.0, measured by scanning electron microscopy (SEM). The outer diameter of the contracted form and lumen are ∼520 nm and ∼300 nm (n = 70), respectively; the contour length of the extended forms is ∼6 µm (n = 17), giving ∼12-fold extension. **(D)** Comparison of natural R-body-mediated toxin delivery (King-Roberts, Garakani, Tao et al., 2026) with the engineered covalent Syn-R-body, functionalized by genetic code expansion (GCE) and bioorthogonal click chemistry to deliver therapeutic payloads into the cytosol.

## Results

### Modular design, engineering, and synthesis of Syn-R-bodies

To harness R-bodies as a therapeutic delivery platform, we designed the Syn-R-body to conjugate both the therapeutic payload and cell-targeting moiety in a modular fashion. We first synthesized Syn-R-bodies with small-molecule fluorophore payloads and small-protein EndoTag targeting moieties (**Figure 2A**). A far-red ATTO-647N-azide and pH-reporting 5-(and-6)-carboxy SNARF-1-azide were chosen as the small-molecule fluorophore payloads to evaluate the efficiencies of binding and uptake. Cation-independent mannose 6-phosphate receptor (CI-MPR) and transferrin receptor (TfR) were selected as the targeting receptors (*52–54*). Both are broadly expressed cell-surface receptors with robust ligand-driven internalization and recycling (*55–57*), making them suitable for benchmarking delivery efficiency across cell types. Their high endocytic flux and well-mapped trafficking can test whether Syn-R-bodies can couple receptor-mediated uptake with efficient endolysosomal-associated release (*58*, *59*).

**Figure 2.**
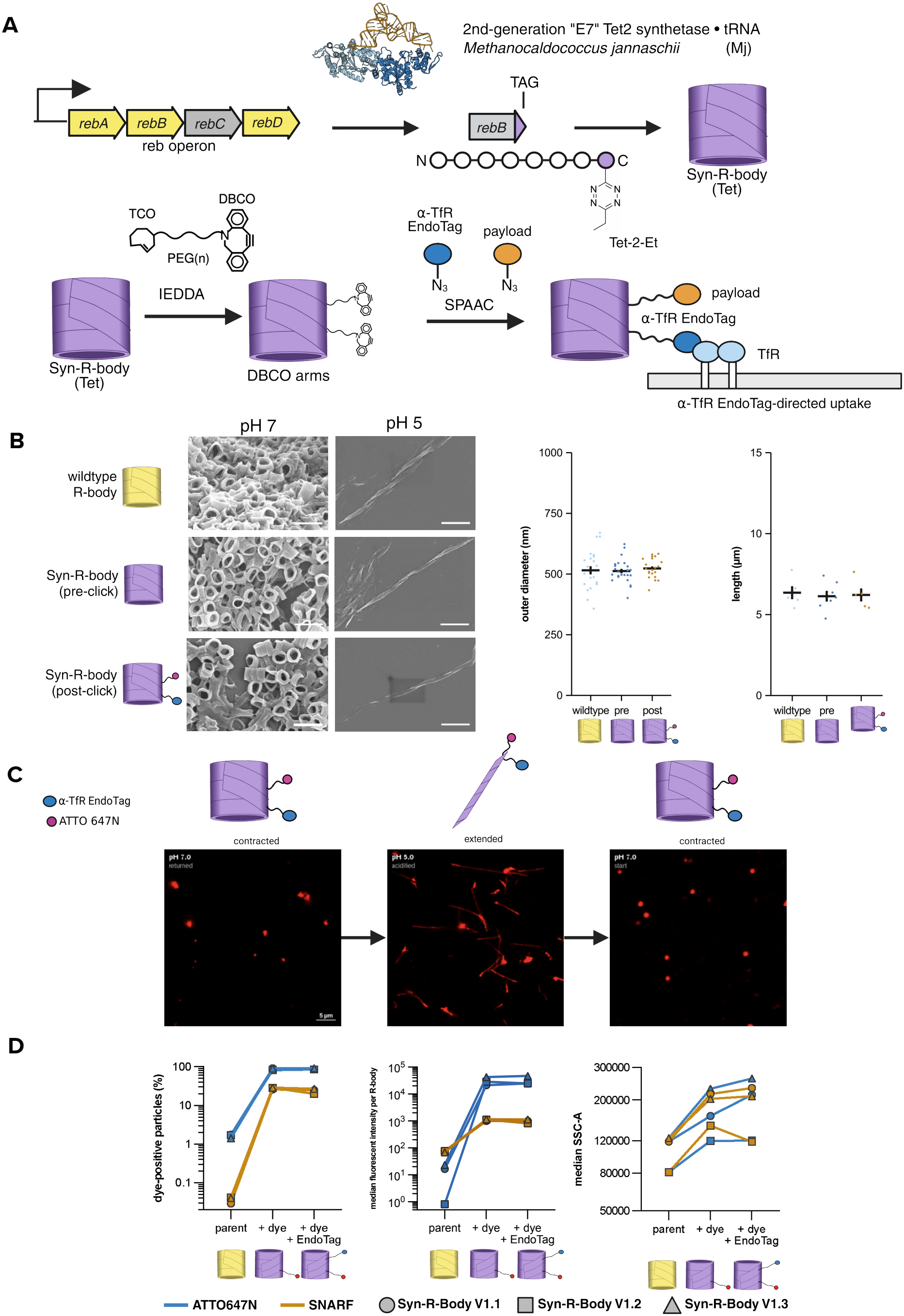
Syn-R-bodies assemble, retain pH-dependent mechanophenotype, and are efficiently conjugated without a change in particle size. **(A)** Construction and post-assembly functionalization of Syn-R-bodies. R-body biosynthetic genes, coding for the structural components, are labeled light yellow (RebA, RebB) and dark yellow (RebD). RebC, implicated in assembly regulation, is labeled light grey. RebB carries a site-specifically incorporated non-canonical amino acid (ncAA, namely, Tet2-Et), installed by an orthogonal tRNA and aminoacyl-tRNA synthetase pair from *Methanocaldococcus jannaschii*. A bifunctional linker is attached via an inverse-electron-demand Diels–Alder (IEDDA) reaction, and receptor-engaging α-TfR EndoTag and a small-molecule fluorophore payload are then conjugated competitively to the Syn-R-body–linker conjugate by strain-promoted azide–alkyne cycloaddition (SPAAC). **(B)** SEMs of wildtype R-bodies and Syn-R-bodies before and after click reaction (+ α-TfR EndoTag / ATTO-647N), after incubation in buffers of pH 7.0 (PBS, contracted) and pH 5.0 (sodium acetate, extended). All six fields are cropped to an identical 5.0 µm width; scale bars, 1 µm. On the right, two panels quantify the outer diameter (pH 7.0, PBS, contracted, n=70) and the contour length (pH 5.0, sodium acetate, extended, n=17). Each point is one particle; bars indicate the mean and standard error of the mean. **(C)** Confocal images of conjugated Syn-R-bodies cycled through buffers of pH 7.0, 5.0, and 7.0, showing that pH-dependent extension is reversible. Scale bar, 5 µm. **(D)** Flow cytometry-based detection of click conjugation and particle size, paired within a construct (Syn-R-body V1.1-V1.3) across two dyes (ATTO-647N, SNARF); n = 6 pairs, each construct serving as its own control. Linker-functionalized Syn-R-bodies were conjugated with azide-dye alone or with azide-dye and *p*-AzF-EndoTag supplied together at a 1:5 dye:EndoTag molar ratio, and dye loading was compared by spectral flow cytometry. Conjugation with ATTO-647N-azide raised the dye-positive fractions to 88 % and median dye per R-body from 14 to 3.1 × 10⁴ a.u. Including EndoTag during the conjugation left both unchanged, at 87 % and 3.2 × 10⁴ a.u.

The Syn-R-body was made possible because of two advances in the field of chemical biology: Genetic Code Expansion (GCE) and bioorthogonal click chemistry (*60–63*). First, we developed a platform to introduce a bioorthogonal reactive handle into the R-bodies via GCE. We engineered *E. coli* to encode RebA, RebB*, RebC, and RebD and conjugated payloads with bioorthogonal click chemistry, in which we reassigned specific stop codons, namely, the amber codon, with an orthogonal transfer RNA (tRNA) and tRNA synthetase to allow incorporation of additional non-canonical amino acids (ncAAs) into specific sites within proteins, such as the *C-* or *N*-termini of R-body monomers. Using GCE, a non-canonical amino acid (ncAA) with a bioorthogonal click handle was introduced into a sub-population of R-body monomers, i.e., Reb proteins (*61*, *62*, *64*, *65*). We engineered a synthetic construct in *E. coli* that encodes the RebA, RebB*\*,* RebC, and RebD proteins under the control of their natural RBS (*34*, *35*, *37*), and we placed an amber codon at the *C*-terminus of *rebB* to prevent the possibility of generating truncated RebB, which could affect the *in situ* self-assembly or pH-triggered conformational change. With this design, either misincorporation at the amber codon or release factor rescue of ribosomal stalling leads to RebB with an additional incorporated amino acid at the *C*-terminus or a full-length wildtype RebB, respectively. The Syn-R-body-producing *E. coli* was further equipped with the constitutively expressed aminoacyl-tRNA synthetase (Tet2-Et RS)/tRNA^Tyr^_CUA_ pair from *Methanocaldococcus jannaschii* (Mj) (*61*, *66*, *67*), such that a 1,2,4,5-tetrazine-containing phenylalanine (Tet2-Et) was incorporated into RebB (*68–70*). We chose Tet2-Et because it reacts with its click-chemistry partner, strained-TCO (*s*-TCO), within minutes (*71–73*) and has near-quantitative suppression efficiency by GCE and *in situ* compatibility for downstream bioorthogonal reactions (*74*, *75*). This modular architecture allows cell-specific targeting moieties, therapeutic payloads, and control-to-release linkers to be added to the Syn-R-body, converting the R-body into a fully synthetic, rapidly reconfigurable nanoparticle for therapeutic applications (**Figure 2A**).

For our small-molecule fluorophore and targeting moiety, we pursued a post-assembly functionalization approach benefiting from the field of bioorthogonal click chemistry (**Figure 2A**). The introduction of a bioorthogonal reactive handle allows for the rapid and biocompatible covalent modification of macromolecules. We introduced a click chemistry conversion arm to provide modularity, to pair the most compatible reactivity, and to preserve handle stability during expression and purification in *E. coli* (*76*, *77*). A bi-arm scaffold bearing two orthogonal click handles allows for addition of the linker to the Syn-R-body, followed by competitive introduction of a targeting moiety and a therapeutic payload to the Syn-R-body linker conjugate. In short, we first installed the dibenzocyclooctyne-PEG_3_-*trans*-cyclooctene (DBCO-PEG_3_-TCO) linker onto tetrazine-bearing Syn-R-bodies by an inverse electron-demand Diels-Alder (IEDDA) reaction (*71*, *78*, *79*). We then used strain-promoted azide-alkyne cycloaddition (SPAAC) to conjugate the resulting DBCO-functionalized Syn-R-bodies to two azide-bearing partners: a small-molecule azido-fluorophore payload and *p*-azido phenylalanine (*p*-AzF)-incorporated EndoTag, which targets recycling receptors (*63*, *80–84*). In the future, we envision adapting a trifunctional linker to introduce two biomolecules, namely, a cell-targeting moiety and a therapeutic payload, through orthogonal chemistries to allow a homogeneous functionalization of Syn-R-bodies, gated by the Cu(I) catalyst (unpublished data).

### GCE and bioorthogonal functionalization do not affect morphology or pH-triggered mechanophenotype of Syn-R-bodies

A fundamental difference between R-bodies and Syn-R-bodies is that R-bodies are hypothesized to associate non-covalently with their toxins, whereas Syn-R-bodies carry their payloads and targeting moieties through covalent conjugation. We therefore asked whether covalent modification impairs R-body morphology or the pH-dependent mechanophenotype. To address this concern, we imaged Syn-R-bodies in both the contracted (pH 7) and extended (pH 5) states by Scanning Electron Microscopy (SEM) (*85*). With both tetrazine incorporation and post-assembly bioorthogonal functionalization with ATTO-647N and α-TfR EndoTag, in the contracted state, the three populations, wildtype R-bodies, unmodified Syn-R-bodies, and functionalized Syn-R-bodies, were closely matched with an outer diameter of ∼520 nm. Acidification extended all three to comparable lengths of ∼6 µm. The pH switch capacity survives engineering, extending the contracted particle ∼12-fold (**Figure 1C, 2B**). Syn-R-bodies retained the same ribbon-like architecture and state-dependent morphology as the unmodified (wildtype) R-body, showing compact, contracted assemblies at neutral pH and extended structures under acidic conditions, with no obvious evidence of fragmentation or aggregation.

To complement the SEM and provide an orthogonal readout on Syn-R-body functionality, we used Airyscan confocal fluorescence microscopy to evaluate the pH-triggered reversible conformational shift (*30*, *31*, *40*). The Syn-R-body and its click-functionalized version exhibited the expected reversible shift, indicating that conjugation did not measurably alter pH-dependent reversible extension and retraction of R-bodies (**Figure 2C**).

Given the ∼500 nm diameter of contracted R-bodies, large enough to register as individual events on a spectral flow cytometer, we utilized spectral flow cytometry to demonstrate the efficiency of bioorthogonal conjugation of Syn-R-body particles competitively conjugated to EndoTag and fluorescent dyes. In previous work, Polka and Silver (*30*) reported that RebA G90A (Syn-R-body V1.2) and Q91R (Syn-R-body V1.3) variants modulate the extension pH to 6.1 and abolish their ability to extend at pH 3, respectively, differing from wildtype R-bodies (Syn-R-body V1.1) with extension at pH 5.7. Relative to a shared unconjugated control, the mean dye-positive fraction in those three Syn-R-bodies rose to 88 % for ATTO-647N-azide and 28 % for 5-(and-6)-carboxy SNARF-1-azide. With EndoTag supplied in the same reaction in those three R-bodies, these reached 87 % and 24 %, respectively (**Figure 2D**). We also note that the higher dye-positive fraction for ATTO-647N-azide may reflect its greater photon yield relative to SNARF-1, so the two fractions are not directly comparable as measures of conjugation efficiency (*86–88*).

### Syn-R-bodies bind to and enter targeted mammalian cells

With an established strategy of R-body synthesis and conjugation, we sought to demonstrate the productive EndoTag-dependent binding to cells. First, we used Syn-R-bodies functionalized with the human transferrin receptor-targeting EndoTag (*54*, *81*) and either the pH-responsive dye 5-(and-6)-carboxy SNARF-1 azide or the far-red ATTO-647N (**Figure 3A**). With ATTO-647N, we first treated HeLa cells with 10 μM EndoTag to saturate available receptors, given its moderate-to-low nM affinity (*54*). We then added the conjugated Syn-R-bodies at 1 or 10 particles per cell for flow cytometry and confocal microscopy live imaging. In flow cytometry experiments, pretreatment with 10 μM EndoTag reduced binding of Syn-R-bodies from 87 % and 99 % to 57 % and 98 % in 1 and 10 Syn-R-body particles per cell treatments, respectively. Compared to the experiment in which we did not add EndoTag during bioconjugation, we observed a 14 % drop in receptor binding only at the 1 particle per cell treatment (**Figure 3B**). We speculate that conjugation with an anionic binder promotes electrostatic repulsion from the glycocalyx (*89–92*) and thereby improves the specificity of targeted cell delivery over wildtype R-bodies or Syn-R-bodies before click functionalization.

**Figure 3.**
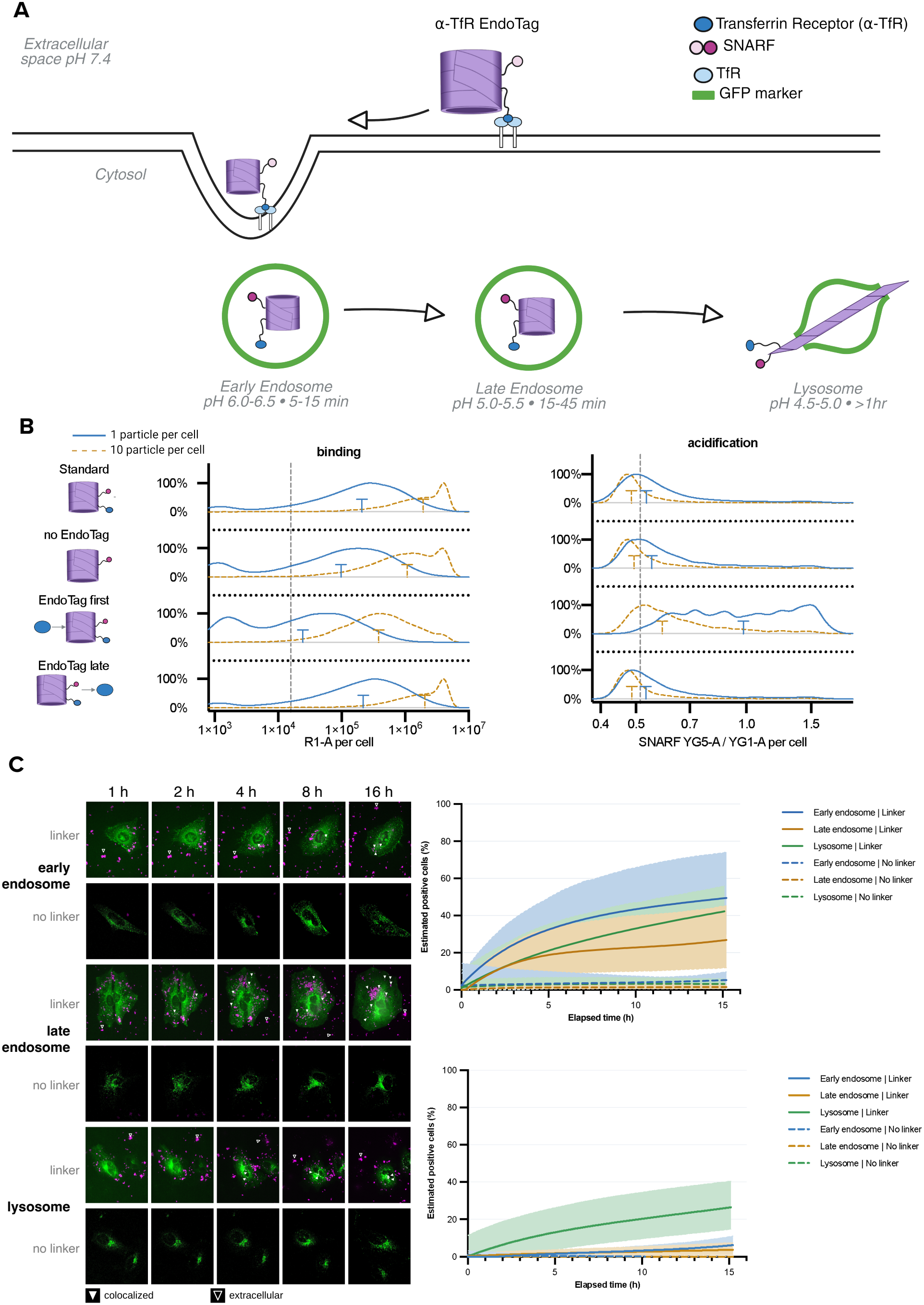
α-TfR EndoTag directs Syn-R-bodies into acidic compartments of cells through a blockable, ligand-dependent route. **(A)** Schematic of α-TfR EndoTag on a Syn-R-body engaging the transferrin receptor at the mammalian cell surface. The complex is internalized and traverses the endolysosomal pathway. Of the two dyes conjugated to the Syn-R-body, ATTO-647N reports localization and SNARF reports compartment pH ratiometrically. **(B)** Flow cytometry showing that pre-treatment with free α-TfR EndoTag before Syn-R-body addition reduces surface binding from 87 % to 57 % at one particle per cell (blue, solid) and 99 % to 98 % at ten (orange, dashed), and lowers the acidified fraction of SNARF^+^ cells from 40 % to 0.9 % at one particle per cell and from 70 % to 21 % at ten. Binding is the ATTO-647N cells (R1-A) below the gating threshold (99th percentile gate, dashed line); acidification is the percentage of SNARF-positive cells below the acidified gating threshold (dashed line). All three thresholds are derived from control populations, where the acidified cut is the 1^st^ percentile of the raw YG5-A/YG1-A ratio in the receptor-blocked arm at one particle per cell, pooled across its three wells (0.5138; n = 1,140 cells), with that single cut applied unchanged to every well. **(C)** Live-imaging colocalization of Syn-R-bodies with GFP markers for the early endosome (Rab5A), late endosome (Rab7A), and lysosome (LAMP1), establishing compartment identity and kinetics. Each point is the cell-count-weighted pooled estimate, and n = 6–18 fields per compartment, condition, and timepoint (0, 1, 2, 4, 8, 16 h). Representative colocalized and extracellular events were highlighted by open and filled arrows. Time courses were plotted against estimated elapsed hours for both persistence settings. Trend plots show the centered estimates and cubic spline fits. The pointwise 95 % bands use the 2.5th and 97.5th percentiles of 1,000 whole-movie bootstrap fits.

We showed that receptor-dependent binding of Syn-R-bodies triggers quantitative trafficking into acidic compartments of HeLa cells with the pH-responsive dye 5-(and-6)-carboxy SNARF-1-azide. Under a single excitation, this dye emits at ∼580 nm in its protonated (acid) form and at ∼640 nm in its deprotonated (base) form, reporting local pH changes (*93*, *94*). In HeLa cells receiving Syn-R-bodies at 1 and 10 particles per cell, the SNARF signal shifted toward the acid form as dosage increased, with 40 % at one and 70 % of SNARF-positive cells at ten particles per cell treatment falling below the acidified threshold. Particles assembled without EndoTag are acidified in 33 % and 62 % of SNARF-positive cells, only modestly below the EndoTag-bearing particles, which likely reflects the same effect seen in the ATTO binding experiment. Saturating the receptor with 10 μM free EndoTag one hour before particle addition suppressed dye acquisition, with SNARF-positive cells falling from 48 % to 18 % at one particle per cell and from 92 % to 58 % at ten. Among the SNARF-positive cells, the acidified fraction fell from 40 % to 0.9 % at one particle per cell and from 73 % to 21 % at ten, shifting the population toward the base form (**Figure 3B**). We also compared the distributions directly: the Kolmogorov–Smirnov distance from matched standard wells was 63 % at one particle per cell and 49 % at ten, against a 5–6 % floor between independent standard wells. Taken together with the ATTO uptake experiment, which samples a potentially more selective population of cells, these results indicate efficient receptor-mediated uptake into the acidifying compartments of mammalian cells, with potency improving and specificity degrading as dosage increases, as reported for other nanoparticle-based drug delivery platforms (*4*, *95*, *96*).

We adapted live confocal microscopy to probe the trafficking of Syn-R-bodies with BacMam GFP-fused Rab5A, Rab7A, and LAMP1, probing for the colocalization of ATTO-labeled Syn-R-bodies with early endosome (Rab5A), late endosome (Rab7A), and lysosome (LAMP1) (*97–102*). Syn-R-body flux was highest through the early endosome (Rab5A), whereas persistent co-localization was only observed with LAMP1-GFP and not Rab5A or Rab7A, at 5 particles per cell (*103–105*). In control cells treated with Syn-R-bodies lacking the DBCO-PEG_n_-TCO linker during bioconjugation to abolish fluorophore-azide or EndoTag-azide conjugation, we observe below 5 % positive cells throughout.

Syn-R-body-carrying cells reach 50 % (Rab5A), 42 % (LAMP1), and 27 % (Rab7A) positive cells by 15 hours. Our results suggest that the rapid (minutes) recycling through the early endosome is the major pathway for Syn-R-body uptake and acidification by engaging the transferrin receptor and canonical uptake pathways. Unbound Syn-R-bodies will therefore localize and persist in the degradative pathway and colocalize with lysosomes (LAMP1^+^, 26 %), but not endosomes, with less than 7 % of positive persistent Rab5A^+^ or Rab7A^+^ colocalizations (*59*, *106*) (**Figure 3C**).

### Syn-R-bodies access the cytosolic space of mammalian cells

We adapted the highly sensitive HiBiT–LgBiT Split Luciferase Endosomal Escape Quantification (SLEEQ) assay to assess the cytosolic reach of Syn-R-bodies (*107–110*). In this assay, cytosolic NanoLuc is reconstituted by the delivery of the 11-aa HiBiT peptide into cells (*111–113*), producing a quantitative luminescent signal. A super stoichiometric amount of a higher-affinity quenching peptide, DrkBiT, was used in the culture medium to suppress background signal in the extracellular space (*114*) (**Figure 4A**).

**Figure 4.**
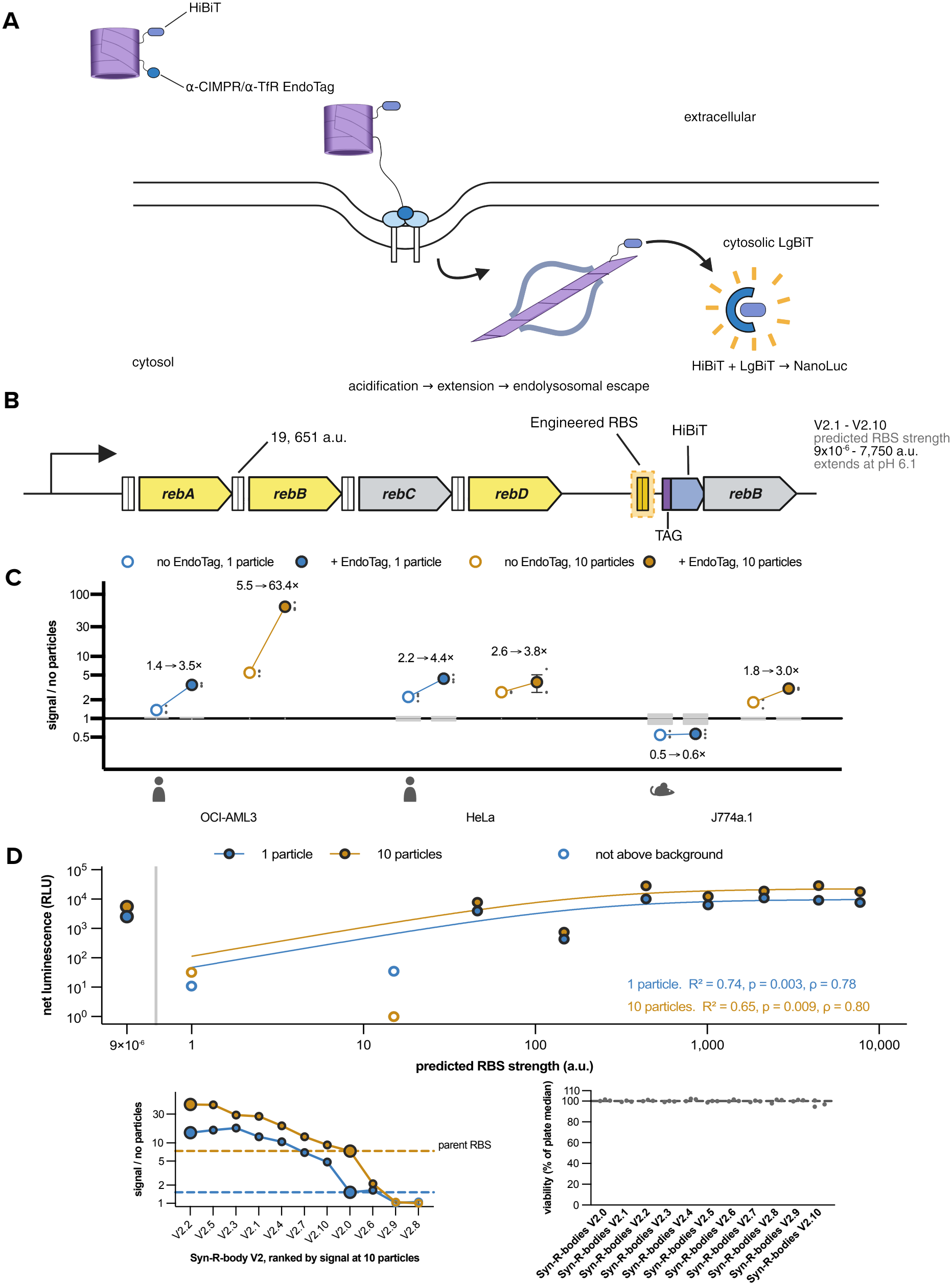
Syn-R-bodies deliver payloads into the cytosolic space with high efficiency. **(A)** Split-luciferase scheme. HiBiT is displayed on the *N*-terminus of RebB* and remains tethered throughout. Targeted Syn-R-body particles are internalized into the acidifying compartment, where extension is hypothesized to disrupt the endolysosomal membrane, allowing HiBiT to reach the cytosolic face and reconstitute active NanoLuc with cytosolically expressed LgBiT. **(B)** Design of the genetically fused HiBiT on the *N*-terminus of a second copy of *rebB\** (TAG–HiBiT–*rebB\** cassette), under a compromised RBS to tune the level of click-handle incorporation and HiBiT fusion. **(C)** Cytosolic access measured by SLEEQ. At ten particles per cell, the signal over no-particle control is 63-fold in OCI-AML3, 3.8-fold in HeLa, and 3.0-fold in murine J774A.1; the corresponding receptor dependence (+ / –α-CI-MPR EndoTag) is 12-fold, 1.5-fold, and 1.7-fold. Points are the mean of n = 3 wells and error bars are the standard errors of the mean, expressed as signal over the matched no-particle wells. The closed and open circles represent the signals with and without EndoTag during bioconjugation. **(D)** The TAG–HiBiT–*rebB\** cassette was placed under ten ribosome binding sites (RBSs) spanning a predicted strength range of 1 to 7,750 a.u., plus one variant with no predicted activity (V2.10, excluded from the fit). The strongest variants reach 43-fold the no particle treatment at ten particles per cell (V2.2) and 18-fold the no particle treatment at one particle per cell (V2.3), with no measurable effect on cell viability. Each point is the median of n = 3 wells. The curve is a saturating fit, y = V_max_ x / (K + x), over the n = 9 variants with a plottable predicted strength. Viability (CellTiter-Glo) is 11 constructs × 3 wells, 97–101 % of the plate median as per-construct means.

Inspired by live imaging results, we adapted the RebA G90A mutant to increase the extension pH from 5.7 to 6.1 (*30*), making it more compatible with the acidic environment reported in the early endosome. With RebA G90A (*30*), we adapted Polka’s compromised RBS, with a computationally predicted strength of 4 a.u. (*115*, *116*), to translate *rebB*\*, yielding Syn-R-body V2.0. Inspired by Polka and Silver’s work (*30*) using a ribosome-binding site (RBS) of compromised strength, we used a compromised RBS to control the stoichiometry of the click-competent tetrazine in an independently expressed copy of RebB protein to preserve R-body functionality. The HiBiT peptide and amber codon at the *N*-terminus of RebB, connected by a flexible G_4_S linker, are incorporated with Tet2-Et to click with the targeting ligand, α-CI-MPR EndoTag (*57*, *80*, *81*, *117*) (**Figure 4B**). We evaluated delivery in OCI-AML3 (human NPM1-mutant acute myeloid leukemia, cancer model) (*118*, *119*), HeLa (human delivery benchmark) (*120*) and J774A.1 (mouse macrophage, a surrogate for mononuclear phagocyte clearance) (*121*, *122*). Delivery was excellent in the OCI-AML3 line, with 63-fold over the untreated cells and 12-fold over the non-targeting control at 10 particles per cell, standing out in comparison to modest delivery in HeLa (4-fold vs. untreated cells) and no conclusive delivery in J774A.1 (3-fold vs. untreated cells) (**Figure 4C**). Because J774A.1 is of murine origin and the EndoTag was designed against the human CI-MPR, we hypothesize the lack of delivery potency as a negative control for non-specific uptake often observed in macrophages (*57*, *81*, *123*, *124*).

RBS optimization was performed in HeLa with TfR-targeted Syn-R-bodies to control payload copy number in the field’s benchmark delivery line of modest cytosolic access, HeLa. To optimize the delivery potency in the context of R-body functionality, we computationally designed a panel of Syn-R-bodies with different RBS strengths driving *rebB*\* from 7750 a.u. to 9x10^-6^ a.u., relative to the native *rebB* RBS strength of 19651 a.u. (*115*, *116*, *125*). Initially, we evaluated the delivery efficiency across a wide range of transformed cell types with a control of dropping EndoTag during bioconjugation. As established in the uptake assay, Syn-R-body potency increases with dosage, along with compromised receptor-mediated specificity. In HeLa cells expressing cytosolic LgBiT, targeted V2.2 Syn-R-bodies consistently produced strong intracellular signals, with delivery efficiencies improved to 43-fold in 10 particles per cell and 15-fold in 1 particle per cell over the PBS mock treatment. In the construct with the most outstanding receptor dependency, Syn-R-body V2.3 has a 12-fold receptor dependency in the 1 particle per cell treatment, which was compromised to 6.5-fold in the 10 particles per cell treatment, with none of the Syn-R-bodies eliciting any viability costs in the 1 and 10 particles per cell treatments (**Figure 4D**). These results provide preliminary confirmation that Syn-R-bodies can be functionalized, targeted, and delivered efficiently into several transformed mammalian cells, providing a robust foundation for the delivery of biological therapeutics.

## Discussion

Syn-R-bodies provide a promising new platform for overcoming a major bottleneck in intracellular biologic delivery, namely endosomal entrapment (*22*, *25*, *27*). Across imaging and functional readouts, the results are consistent with a two-step mechanism. First, Syn-R-bodies enter cells through receptor-mediated uptake, with potential contributions from endocytosis and proximity-promoted macropinocytosis, depending on cell type and ligand density (*122–124*). Second, as endolysosomal pH decreases during maturation (*59*, *106*, *126*, *127*), the Syn-R-body undergoes a conformational transition, promoting endolysosomal-associated release into the cytosolic space (*23*, *58*, *105*, *128*, *129*). While the present study does not resolve the molecular details of whether the release reflects transient membrane permeabilization, destabilization, or another pathway (*130–133*), its pH dependence, coupled with redistribution away from punctate endosomal patterns, supports an endolysosome-localized, acidification-gated escape process rather than nonspecific plasma membrane leakage or cellular uptake.

Our approach integrates genetic code expansion with bioorthogonal click chemistry (*65*, *134*, *135*) to functionalize an insoluble, self-assembling protein ribbon into a modular, plug-and-play delivery chassis. This strategy addresses two practical challenges, namely, engineering self-assembling protein scaffolds (*136*, *137*) and enabling rapid swapping of targeting moieties and therapeutic payloads onto an unmodified core scaffold (*138–141*). By using site-specific non-canonical amino acid handles installed by genetic code expansion and bioorthogonal click reactions for conjugation, Syn-R-bodies become a general platform rather than a single-purpose construct. This modularity also enables systematic tuning of ligand identity and density, polymer composition and length, and cargo stoichiometry while holding the scaffold architecture constant (*140*, *142*), essential for building structure–function relationships and accelerating iteration. This strategy contrasts with that of natural R-bodies, which are thought to release toxins complexed non-covalently upon pH-induced changes (*41*). As the molecular mechanism of natural R-bodies is further elucidated, it may also be fruitful to develop a non-covalent Syn-R-body platform.

This technology platform is adaptable for a wide range of disease targets with modular therapeutic payloads. For CRISPR/Cas systems, delivery enables genome editing, often requiring integrity management of the metastable RNP and nuclear access (*7–9*, *19*). For RNA cargos, such as mRNA or siRNA, delivery must protect the payload from degradation and enable engagement of cytosolic translation or RNA-interference machinery with chemical modification and/or encapsulation (*3*, *5*, *6*). For protein therapeutics, delivery must achieve sufficient cytosolic concentration, maintain folding and activity, and provide adequate residence time in the proper cellular compartments (*112*, *143*, *144*). The molecular strategies developed here, receptor-mediated uptake coupled to pH-triggered endolysosomal release, are broadly compatible with these modalities, but cargo-specific optimization is required, including tuning release kinetics, improving nuclear access for gene editors, and enhancing serum stability for nucleic acids.

Viral pH-responsive fusogens, such as VSV-G and influenza hemagglutinin, perform highly efficient endosomal escape to access the host cytosol (*145*, *146*). Inspired by this method, conjugating fusogens to non-viral vectors, such as FAST proteins in proteolipid vehicles (*48*), VSV-G on extracellular vesicles (*147*), and the Gag/VSV-G architecture of engineered virus-like particles (*148*), has advanced delivery efficiency. Despite offering low immunogenicity and high packaging capacity, purely synthetic nanoparticles remain capped near 10 % of endocytosed particles (*20–26*), necessitating new strategies with a distinct mechanism of cytosolic access. Similarly to viruses, bacteria have evolved various mechanisms to deliver toxic payloads into the cytosol of their hosts. The translocation domains of *Pseudomonas* exotoxin A and diphtheria toxin deliver catalytic payloads into the host cytosol by distinct retrograde and pore-forming routes (*149*, *150*). Additionally, mechanical disruption has been leveraged by bacteria to deliver macromolecular toxins. Extracellular contractile injection systems (eCISs) puncture the plasma membrane from outside the cell and deliver protein payloads (*51*). Similarly, R-bodies extend within the low-pH environment of the phagolysosome to deliver toxins into the cytosol. Unlike other platforms with restricted cargo class or production methodologies, the Syn-R-body, as a non-viral platform, can be functionalized with cell-targeting and payload moieties via bioorthogonal chemistries with defined stoichiometry, providing a modular platform for therapeutic drug delivery. At ∼500 nm, however, Syn-R-bodies are an order of magnitude larger than LNPs or VLPs, which raises the risk of complement activation, mononuclear-phagocyte clearance, and metabolic turnover (*151*). Finally, pre-existing human immunity to R-bodies has not been reported, and we were unable to raise antibodies against Reb proteins in multiple independent immunization campaigns across several mammalian hosts; however, this does not establish that they are non-immunogenic in humans. Ongoing work is systematically evaluating the immunogenic risks associated with the R-body and its engineered version, the Syn-R-body.

The translational promise of Syn-R-bodies depends on extending these *in vitro* demonstrations to *in vivo* delivery, where biodistribution, clearance, and immunogenicity often constrain performance. The receptor targets explored here, TfR and CI-MPR, are attractive starting points because they are ubiquitously expressed and participate in recycling pathways that may support repeated engagement and internalization (*53*, *57*, *152–154*). At the same time, ubiquitous expression can reduce tissue specificity and increase exposure in off-target organs (*152*, *155*), so future *in vivo* studies with reporters of cytosolic access will directly quantify tissue distribution, pharmacokinetics, and receptor engagement dynamics, alongside immune profiling against both the protein scaffold and polymer components. Through liver-detargeting strategies based on rational design and directed evolution, combined with retargeting strategies using receptor-binding peptides, scFvs, and VHHs, AAV vectors have extended their *in vivo* reach from the liver to the CNS, muscle, retina, and heart (*156–159*). Similar strategies applied during the development of AAV vectors might inspire diversity mining, directed evolution, and *de novo* design of Syn-R-bodies. As an ongoing effort, we have characterized several pH-responsive R-bodies of a much smaller size by heterologous expression in *E. coli*.

In conclusion, this study establishes Syn-R-bodies as a modular cytosolic delivery platform that combines receptor-targeted internalization with pH-triggered endosomal release, potentially addressing a central limitation in intracellular delivery of large biomolecular therapeutics. Syn-R-bodies provide a practical route to site-specific, reconfigurable functionalization of a self-assembling protein polymer with a reversible extensile-contractile mechanophenotype, with GCE and click chemistry enabling rapid cargo and ligand interchange and systematic tuning of performance. The next critical steps are to map delivery efficiency across therapeutically relevant functional cargo classes and to assess *in vivo* behavior, including tissue distribution, clearance, immunogenicity, and safety. Supplying mechanical endosomal escape from Syn-R-bodies to other emerging technologies, such as LNPs, might point toward a modular route to cytosolic delivery of biological therapeutics *in vivo*.

## Materials and Methods

### Mammalian cell culture

HeLa CCL-2 and HEK-293T cells (ATCC) were maintained in Dulbecco’s modified Eagle’s medium (DMEM; Gibco, 10566024) supplemented with 10 % (v/v) fetal bovine serum (FBS; Sigma-Aldrich, F0926) and 1 % (v/v) penicillin–streptomycin (Gibco, 15070063) at 37 °C in a humidified atmosphere containing 5 % CO₂. Cells were passaged at 70–80 % confluency using 0.25 % trypsin–EDTA (Gibco, 25200072). Cell cultures were routinely tested for mycoplasma contamination using a Mycoplasma Detection Kit (Southern Biotechnology, 103259-632).

### Bacterial strains and culture

*Escherichia coli* strains were routinely grown at 37°C, unless otherwise noted, in lysogeny broth (LB). Liquid cultures were shaken at 250 rpm, unless otherwise noted.

### Plasmid construction

We have constructed our plasmids in *E. coli* DH10B or OmniMax (lentiviral constructs) strains, detailed in the supplemental materials. For all recombinant expression of the R-bodies, Syn-R-Bodies, Endotags, nanobodies, and therapeutic payloads, we cloned the plasmids from synthetic genes (Twist Biosciences) optimized for *E. coli* codon usage via Golden Gate assembly into the IPTG-inducible backbone, pRBP001. All newly constructed plasmids were validated with Whole-plasmid Next-Generation Sequencing (Plasmidsaurus).

### Recombinant protein expression and purification

IPTG-inducible plasmids of R-bodies, therapeutic payloads, and targeting *de novo* binders were transformed into electrocompetent *E. coli* BL21 (recombinant proteins and therapeutic payloads) or C43 (R-bodies) and selected on kanamycin-LB or spectinomycin-LB plates for GCE. For genetic code expansion of a clickable non-canonical amino acid, pAJ E3-E7 (Addgene Plasmid #214359) and pDule2-*p*CNF (Addgene Plasmid #85495) were used to supply the orthogonal tRNA and its tRNA synthetase. The overexpression culture was grown from a 1:100 saturated overnight starter culture in autoinduction medium for 48 hours at 250 rpm and 20 °C (recombinant therapeutic payloads) or 37 °C (EndoTag targeting moiety and R-bodies). After harvesting by centrifugation at 4100 × g for 30 minutes, the pellets were snap-frozen in liquid nitrogen and stored at -80°C until further purification. Binding/washing buffer was prepared by adding 3.5 mL of 2 M imidazole stock to 350 mL of buffer of 20 mM HEPES, 150 mM NaCl, and 5 mM TCEP, yielding a final imidazole concentration of 20 mM. Elution buffer was prepared by adding 5 mL of 2 M imidazole to 15 mL of the same buffer to a final volume of 20 mL (500 mM imidazole final). Frozen cell pellets were thawed and resuspended in 30 mL of binding buffer, transferred to a 50 mL conical tube, and supplemented with one complete EDTA-free protease inhibitor tablet (Roche) by gentle inversion. Lysozyme (Sigma L-7651, 6 mg), DNase I (0.6 mg), and MgCl₂ (1 mM stock) were then added. The suspension was incubated at room temperature for 10 min without agitation, followed by 60 min in a French Press. Lysates were transferred to 38 mL high-speed centrifuge tubes and clarified by centrifugation at 15,000 × g for 45 min in a pre-cooled (4 °C) centrifuge. The clarified supernatant was decanted into a fresh conical tube and carried forward directly into IMAC purification. With equilibrated His GraviTrap™ columns, the lysate was loaded and washed 10 times with the column volume and eluted in 2 mL of elution buffer. After overnight dialysis (Slide-A-Lyzer™ G3 Dialysis Cassettes, 10K MWCO) in a buffer of 20 mM HEPES, 150 mM NaCl, 1 mM β-Mercaptoethanol, proteins were concentrated with Amicon Ultra centrifugal filter units (30000 or 3500 MWCO). Protein identity was verified with SDS-PAGE and rapid instant Coomassie Blue Staining (Abcam). Proteins were then aliquoted and snap-frozen in liquid nitrogen and stored in a -80°C freezer until further assay or analysis.

### Purification of Syn-R-bodies

*E. coli* expressing Syn-R-bodies was grown for 24 h at 37 °C in autoinduction media supplemented with 50 μg/mL kanamycin and 50 μg/mL spectinomycin. Cells were pelleted via centrifugation at 4100 x g for 30 minutes, and the supernatant was removed. Cell pellets were frozen, then thawed in a 9 mL lysis buffer (DPBS, pH 7.4, 1.5mg/mL lysozyme). Once thawed, lysates were treated with 250 U of Pierce Universal Nuclease for Cell Lysis (ThermoFisher), on ice for 1 hour. Lysates were then treated with sodium dodecyl sulfate at a final concentration of 5 % and incubated at 4°C overnight. R-bodies were pelleted via centrifugation at 4100 x g for 1 hour, and the supernatant, containing all SDS-soluble components, was removed. R-body pellets were then washed 10X by resuspension in DPBS (pH 7.4) and pelleted as above. Purified R-bodies were stored as pellets at 4 °C in the dark.

### Bioorthogonal chemistry

R-bodies were dual-functionalized with a targeting *de novo* binder (EndoTag) bearing a genetically encoded *p*-azido-l-phenylalanine (pAzF, ∼20 % incorporation by genetic code expansion estimated by SDS-PAGE and Coomassie staining of PEG-5000 gel mass shift assay) and an ATTO-azide fluorophore using a sequential inverse electron demand Diels–Alder (IEDDA) / strain-promoted azide–alkyne cycloaddition (SPAAC) strategy with a DBCO–PEG3–TCO bi-arm linker (BroadPharm). Reactions were assembled at a 25-nmol R-body scale (25 µM final, quantified by BCA assay) in a 1 mL total volume. In the competition condition, tetrazine-displaying R-bodies (25 nmol) were first reacted with the TCO-PEG_3_-DBCO bi-arm linker (2.5 nmol, 1:4 reactive sites, assuming RebB is 40 % of monomers in an R-body) for 10 min at room temperature to drive IEDDA conjugation. EndoTag–N₃ (62.5 nmol, 20 % reactive azide, 5× over DBCO arm) and ATTO-azide (12.5 nmol, 5× over DBCO arm) were then added simultaneously, giving a 1:1 azide competition with 30× total azide over the DBCO arm. The reaction was brought to 1000 µL with PBS and incubated for 2 h at room temperature in the dark to allow SPAAC competitive bioconjugation.

Unconjugated EndoTag-azide and ATTO-azide were removed by six successive rounds of centrifugation at 14,000 × g for 10 min at 4 °C, with resuspension of the pelleted R-bodies between spins. After the final wash, white Syn-R-Body pellets were resuspended in 100 µL DPBS. Total protein concentration for each conjugate was determined using the SpectraFlow cytometer (Cytek Aurora, 5 lasers). ATTO-azide incorporation was estimated in parallel by reading 100 µL of conjugate at λ_ex_ 640 nm / λ_em_ 670 nm.

A detailed bioconjugation protocol, including the click chemistry strategy, biochemical validation, and particle counting, will be described in a separate publication.

### Mammalian cell line construction

Lentivirus for HeLa cell line construction was produced in HEK293FT cells (ThermoFisher) using a second-generation lentiviral packaging system. Two days before transfection, 1 million HEK293FT cells were seeded per 6 cm tissue culture dish in 4.5 mL of DMEM containing 10 % FBS, glutamax, and penicillin/streptomycin. One day before transfection, the medium was replaced with DMEM containing 20 % FBS. On the day of transfection, for each dish, 2 µg of transfer plasmid, 2 µg of psPAX2 (Addgene #12260), 1 µg of pMD2.G (Addgene #12259), and 15 µL of TransIT®-LT1 transfection reagent (Mirus Bio) were prepared in 600 µL Opti-MEM, mixed gently by pipetting, and incubated for 30 min before being added dropwise to the cells. After 8 hours, the media were replaced with 3 mL of DMEM containing 20 % FBS. Virus-containing media were harvested at 24 and 48 hours post-transfection, pooled, clarified by centrifugation (500 × g for 5 min at 4 °C), concentrated using a Lenti-X^TM^ concentrator (Takara Bio), and stored at -80 ℃ until use.

For HeLa cell transduction, cells were grown in 6-well plates containing 2 mL of complete DMEM medium. Once the cells reached 40-60% confluence, the medium was removed and replaced with 1.5 mL of complete DMEM containing lentiviral particles and 5 µg/mL polybrene. The medium was replaced after 24 hours and selected in antibiotics with resistance genes supplied in the lentivirus constructs.

### Physical characterization of Syn-R-bodies

Purified R-bodies were suspended in 1 mL neutral buffer (PBS pH 7.0) or acidic buffer (0.1 M sodium acetate pH 5.0), pelleted at 16,873 × g for 1 minute, then resuspended again to ensure complete buffer exchange. R-bodies were again pelleted, then resuspended in 1mL pre-fixative solution (2 % paraformaldehyde, 2. 5 % glutaraldehyde, 0.0075 % L-lysine in either PBS at pH 7 or 0.1 M sodium acetate at pH 5) and incubated at 21°C for 30 min in the dark. R-bodies were pelleted, then washed in 1mL sterile buffer and fixed in 2.5 % glutaraldehyde in PBS at pH 7 or 0.1 M sodium acetate at pH 5 at 21°C for 30 min in the dark. Fixed pellets were washed twice in buffer and desalted through a series of 1 mL buffer dilutions (25 %, 50 %, 75 %, 95 %, 2 × 100 % Milli-Q water) in buffer. R-bodies were then resuspended in 20 µL of water, loaded onto silicon glass chips, and dried in a vacuum desiccator over desiccant beads. Chips were adhered using PELCO Tabs TM (Ted Pella) onto 12.7 x 6 mm, grooved-edge aluminum pins. Samples were then sputter-coated 2X with Au/Pd and imaged using a Zeiss Sigma VP SEM.

### Fluorescent imaging of Syn-R-body

Purified R-bodies modified with ATTO-647N-azide and EndoTag-TfR were resuspended in PBS pH 7, then buffer-exchanged via centrifugation and resuspension in relevant pH buffer (PBS pH 7 or 0.1 M sodium acetate pH 5). R-bodies were spotted onto a glass slide, covered with a glass coverslip, sealed with nail polish, then imaged on a Zeiss LSM800 Airyscan confocal microscope.

### Luciferase complementation assay

HeLa cells transduced with cytosolically expressed LgBiT were grown to 60-70 % confluence in a TC-treated white 96-well plate. Cells were treated with conjugated Syn-R-bodies at various concentrations for 24 hours with 1x DrkBiT (Promega) and reagents of the Nano-Glo® Live Cell Assay System (Promega) to read out with a plate reader after washing twice with DPBS to remove dead cells from the media.

### Live confocal imaging

For live-cell imaging, 5000 cells were seeded per well into 8-well chamber slides and allowed to adhere overnight prior to treatment. The night before the experiment, cells were treated with Cell Light-GFP (BacMam 2.0; Thermo Fisher) per well to label Rab5A⁺, Rab7A⁺, and LAMP1⁺ cells, which mark early endosomes, late endosomes, and lysosomes, respectively.

R-body candidates were defined as fluorescent objects segmented from the A647 projection. CellProfiler applied global two-class Otsu thresholding with a threshold correction factor of 1.01 and a Gaussian threshold smoothing scale of 2. Bright objects that touched one another were separated using intensity peaks and intensity-based dividing lines. The typical diameter was set to 5 to 40 pixels for object identification. Vesicle candidates were defined as GFP-positive objects segmented from the median-filtered GFP projection. CellProfiler used adaptive three-class Otsu thresholding with a 15-pixel window, log transformation enabled, and the middle intensity class assigned to the foreground. The Gaussian threshold smoothing scale was 1, and the threshold correction factor was 1.02. Touching objects were separated by intensity. Diameter filtering was enabled, retaining vesicles of 4 to 12 pixels in the early- and late-endosome pipeline and 4 to 20 pixels in the lysosome pipeline. For each time point, a maximum-intensity projection was calculated independently across the available Z planes in each channel. Two sequential MaskObjects steps classified the segmented R-bodies by location. The first step required at least 50 % of the R-body object area to overlap the cell mask and recorded the retained objects as RbodiesInCells. The second step used that retained object set as its input and required at least 75 % overlap with the vesicle mask to generate RbodiesInVesicles. For tracking, the frame-level association tables also checked that the vesicle belonged to the same parent cell and mapped retained fragments back to original R-body labels for distinct-object counts. CellProfiler exported frame measurements and outline overlays showing the cell masks, detected objects, and retained colocalizations for visual review. Fiji TrackMate 8.1.6 workflow used centroids derived from the same segmentation masks and applied sparse linear assignment with linking distances of 12 pixels for vesicles and R-bodies and 40 pixels for cells. In the no-persistence analysis, a frame contributed whenever it contained a qualifying association. For vesicle persistence, the same vesicle and parent cell had to be linked across at least three consecutive acquisition frames, with positive endpoints and up to one internal frame without a qualifying signal. Persistent whole-cell R-body counts required adjacent links for the same observed R-body and parent cell across at least three frames.

## Acknowledgments

We thank the Mass Spectrometry Core, Confocal and Specialized Microscopy Core, NMR Core, Flow Cytometry Core (Columbia Stem Cell Initiative), and Precision Biomolecular Characterization Facility (PBCF) at Columbia University for providing access to state-of-the-art biophysical and biochemical instrumentation. We also thank Axel Cannon, Maurice Chakour, Anna V.L. Goldsamt, Enrique A. Salazar, and Olivia Young for their experimental contributions, Jenna Kira and David M. Rios for their contributions to data visualization, and Alexa M. Price-Whelan for her contributions to manuscript drafting and editing. We thank Wendy K. Chung, Barbara Corneo, Charles A. LeDuc, Rudolph L. Leibel, Jonathan S. Owen, Alexa M. Price-Whelan, Michel W.J. Sadelain, Hemanta Sarmah, Benjamin D. Stein, Theresa C. Swayne, and Vidhu V. Thaker for insightful discussions.

During the preparation of this work, the authors used Claude Opus 5.0 for data analysis and manuscript proofreading. After using these tools and services, the authors reviewed and edited the content as needed and take full responsibility for the content of the manuscript.

## Author contributions

Conceptualization: TT, KG, LEPD, VWC

Methodology: TT, KG, DTKR, KVL, LEPD, VWC

Investigation: TT, KG, DTKR, KVL, LEPD, VWC

Visualization: TT, KG, DTKR, KVL, LEPD, VWC

Funding acquisition: TT, KG, DTKR, LEPD, VWC

Project administration: LEPD, VWC

Supervision: TT, KG, DTKR, LEPD, VWC

Writing - original draft: TT, KG, DTKR, LEPD, VWC

Writing - review & editing: TT, KG, DTKR, LEPD, VWC

## Data and materials availability

All other data needed to evaluate the conclusions in the manuscript are present in the manuscript and/or the Supplementary Materials. All strains created for use in this study are available upon reasonable request.

## References and Notes

1. J. T. Bulcha, Y. Wang, H. Ma, P. W. L. Tai, G. Gao, Viral vector platforms within the gene therapy landscape. Signal Transduct. Target. Ther. 6, 53 (2021).

2. D. Wang, P. W. L. Tai, G. Gao, Adeno-associated virus vector as a platform for gene therapy delivery. Nat. Rev. Drug Discov. 18, 358–378 (2019).

3. X. Hou, T. Zaks, R. Langer, Y. Dong, Lipid nanoparticles for mRNA delivery. Nat. Rev. Mater. 6, 1078–1094 (2021).

4. M. J. Mitchell, M. M. Billingsley, R. M. Haley, M. E. Wechsler, N. A. Peppas, R. Langer, Engineering precision nanoparticles for drug delivery. Nat. Rev. Drug Discov. 20, 101–124 (2021).

5. K. Paunovska, D. Loughrey, J. E. Dahlman, Drug delivery systems for RNA therapeutics. Nat. Rev. Genet. 23, 265–280 (2022).

6. D. Adams, A. Gonzalez-Duarte, W. D. O’Riordan, C.-C. Yang, M. Ueda, A. V. Kristen, I. Tournev, H. H. Schmidt, T. Coelho, J. L. Berk, K.-P. Lin, G. Vita, S. Attarian, V. Planté-Bordeneuve, M. M. Mezei, J. M. Campistol, J. Buades, T. H. Brannagan 3rd, B. J. Kim, J. Oh, Y. Parman, Y. Sekijima, P. N. Hawkins, S. D. Solomon, M. Polydefkis, P. J. Dyck, P. J. Gandhi, S. Goyal, J. Chen, A. L. Strahs, S. V. Nochur, M. T. Sweetser, P. P. Garg, A. K. Vaishnaw, J. A. Gollob, O. B. Suhr, Patisiran, an RNAi therapeutic, for hereditary transthyretin amyloidosis. N. Engl. J. Med. 379, 11–21 (2018).

7. A. C. Komor, Y. B. Kim, M. S. Packer, J. A. Zuris, D. R. Liu, Programmable editing of a target base in genomic DNA without double-stranded DNA cleavage. Nature 533, 420–424 (2016).

8. N. M. Gaudelli, A. C. Komor, H. A. Rees, M. S. Packer, A. H. Badran, D. I. Bryson, D. R. Liu, Programmable base editing of A•T to G•C in genomic DNA without DNA cleavage. Nature 551, 464–471 (2017).

9. A. V. Anzalone, P. B. Randolph, J. R. Davis, A. A. Sousa, L. W. Koblan, J. M. Levy, P. J. Chen, C. Wilson, G. A. Newby, A. Raguram, D. R. Liu, Search-and-replace genome editing without double-strand breaks or donor DNA. Nature 576, 149–157 (2019).

10. S. L. Maude, T. W. Laetsch, J. Buechner, S. Rives, M. Boyer, H. Bittencourt, P. Bader, M. R. Verneris, H. E. Stefanski, G. D. Myers, M. Qayed, B. De Moerloose, H. Hiramatsu, K. Schlis, K. L. Davis, P. L. Martin, E. R. Nemecek, G. A. Yanik, C. Peters, A. Baruchel, N. Boissel, F. Mechinaud, A. Balduzzi, J. Krueger, C. H. June, B. L. Levine, P. Wood, T. Taran, M. Leung, K. T. Mueller, Y. Zhang, K. Sen, D. Lebwohl, M. A. Pulsipher, S. A. Grupp, Tisagenlecleucel in children and young adults with B-cell lymphoblastic leukemia. N. Engl. J. Med. 378, 439–448 (2018).

11. S. S. Neelapu, F. L. Locke, N. L. Bartlett, L. J. Lekakis, D. B. Miklos, C. A. Jacobson, I. Braunschweig, O. O. Oluwole, T. Siddiqi, Y. Lin, J. M. Timmerman, P. J. Stiff, J. W. Friedberg, I. W. Flinn, A. Goy, B. T. Hill, M. R. Smith, A. Deol, U. Farooq, P. McSweeney, J. Munoz, I. Avivi, J. E. Castro, J. R. Westin, J. C. Chavez, A. Ghobadi, K. V. Komanduri, R. Levy, E. D. Jacobsen, T. E. Witzig, P. Reagan, A. Bot, J. Rossi, L. Navale, Y. Jiang, J. Aycock, M. Elias, D. Chang, J. Wiezorek, W. Y. Go, Axicabtagene ciloleucel CAR T-cell therapy in refractory large B-cell lymphoma. N. Engl. J. Med. 377, 2531–2544 (2017).

12. C. H. June, M. Sadelain, Chimeric antigen receptor therapy. N. Engl. J. Med. 379, 64–73 (2018).

13. A. Mackensen, F. Müller, D. Mougiakakos, S. Böltz, A. Wilhelm, M. Aigner, S. Völkl, D. Simon, A. Kleyer, L. Munoz, S. Kretschmann, S. Kharboutli, R. Gary, H. Reimann, W. Rösler, S. Uderhardt, H. Bang, M. Herrmann, A. B. Ekici, C. Buettner, K. M. Habenicht, T. H. Winkler, G. Krönke, G. Schett, Anti-CD19 CAR T cell therapy for refractory systemic lupus erythematosus. Nat. Med. 28, 2124–2132 (2022).

14. F. Müller, J. Taubmann, L. Bucci, A. Wilhelm, C. Bergmann, S. Völkl, M. Aigner, T. Rothe, I. Minopoulou, C. Tur, J. Knitza, S. Kharboutli, S. Kretschmann, I. Vasova, S. Spoerl, H. Reimann, L. Munoz, R. G. Gerlach, S. Schäfer, R. Grieshaber-Bouyer, A.-S. Korganow, D. Farge-Bancel, D. Mougiakakos, A. Bozec, T. Winkler, G. Krönke, A. Mackensen, G. Schett, CD19 CAR T-cell therapy in autoimmune disease - A case series with follow-up. N. Engl. J. Med. 390, 687–700 (2024).

15. J. G. Rurik, I. Tombácz, A. Yadegari, P. O. Méndez Fernández, S. V. Shewale, L. Li, T. Kimura, O. Y. Soliman, T. E. Papp, Y. K. Tam, B. L. Mui, S. M. Albelda, E. Puré, C. H. June, H. Aghajanian, D. Weissman, H. Parhiz, J. A. Epstein, CAR T cells produced in vivo to treat cardiac injury. Science 375, 91–96 (2022).

16. T. L. Hunter, Y. Bao, Y. Zhang, D. Matsuda, R. Riener, A. Wang, J. J. Li, F. Soldevila, D. S. H. Chu, D. P. Nguyen, Q.-C. Yong, B. Ross, M. Nguyen, J. Vestal, S. Roberts, D. Galvan, J. B. Vega, D. Jhung, M. Butcher, J. Nguyen, S. Zhang, C. Fernandez, J. Chen, C. Herrera, Y. Kuo, E. M. Pica, G. Mondal, A. L. Mammen, J. Scholler, S. P. Tanis, S. A. Sievers, A. M. Frantz, G. B. Adams, L. Shawver, R. Farzaneh-Far, M. Rosenzweig, P. P. Karmali, A. I. Bot, C. H. June, H. Aghajanian, In vivo CAR T cell generation to treat cancer and autoimmune disease. Science 388, 1311–1317 (2025).

17. M. C. Milone, U. O’Doherty, Clinical use of lentiviral vectors. Leukemia 32, 1529–1541 (2018).

18. J. L. Shirley, Y. P. de Jong, C. Terhorst, R. W. Herzog, Immune responses to viral gene therapy vectors. Mol. Ther. 28, 709–722 (2020).

19. J. D. Gillmore, E. Gane, J. Taubel, J. Kao, M. Fontana, M. L. Maitland, J. Seitzer, D. O’Connell, K. R. Walsh, K. Wood, J. Phillips, Y. Xu, A. Amaral, A. P. Boyd, J. E. Cehelsky, M. D. McKee, A. Schiermeier, O. Harari, A. Murphy, C. A. Kyratsous, B. Zambrowicz, R. Soltys, D. E. Gutstein, J. Leonard, L. Sepp-Lorenzino, D. Lebwohl, CRISPR-Cas9 in vivo gene editing for transthyretin amyloidosis. N. Engl. J. Med. 385, 493–502 (2021).

20. A. Jozić, C. Le Roux, J. Kim, M. Berchel, D. K. Sahel, E. K. Bodi, M. Palumbo, A. Vasudevan, N. T. V. Murthy, Y. Eygeris, M. Gautam, E. Bloom, A. P. Barnes, P.-A. Jaffrès, G. Sahay, In vivo endosomal escape assay identifies mechanisms for efficient hepatic LNP delivery. Nat. Biotechnol., doi: 10.1038/s41587-026-03022-6 (2026).

21. H. Liu, M. Z. Chen, T. Payne, C. J. H. Porter, C. W. Pouton, A. P. R. Johnston, Beyond the endosomal bottleneck: Understanding the efficiency of mRNA/LNP delivery. Adv. Funct. Mater. 34 (2024).

22. J. Gilleron, W. Querbes, A. Zeigerer, A. Borodovsky, G. Marsico, U. Schubert, K. Manygoats, S. Seifert, C. Andree, M. Stöter, H. Epstein-Barash, L. Zhang, V. Koteliansky, K. Fitzgerald, E. Fava, M. Bickle, Y. Kalaidzidis, A. Akinc, M. Maier, M. Zerial, Image-based analysis of lipid nanoparticle-mediated siRNA delivery, intracellular trafficking and endosomal escape. Nat. Biotechnol. 31, 638–646 (2013).

23. G. Sahay, W. Querbes, C. Alabi, A. Eltoukhy, S. Sarkar, C. Zurenko, E. Karagiannis, K. Love, D. Chen, R. Zoncu, Y. Buganim, A. Schroeder, R. Langer, D. G. Anderson, Efficiency of siRNA delivery by lipid nanoparticles is limited by endocytic recycling. Nat. Biotechnol. 31, 653–658 (2013).

24. A. Wittrup, A. Ai, X. Liu, P. Hamar, R. Trifonova, K. Charisse, M. Manoharan, T. Kirchhausen, J. Lieberman, Visualizing lipid-formulated siRNA release from endosomes and target gene knockdown. Nat. Biotechnol. 33, 870–876 (2015).

25. S. Chatterjee, E. Kon, P. Sharma, D. Peer, Endosomal escape: A bottleneck for LNP-mediated therapeutics. Proc. Natl. Acad. Sci. U. S. A. 121, e2307800120 (2024).

26. K. Mrksich, M. S. Padilla, M. J. Mitchell, Breaking the final barrier: Evolution of cationic and ionizable lipid structure in lipid nanoparticles to escape the endosome. Adv. Drug Deliv. Rev. 214, 115446 (2024).

27. S. F. Dowdy, Overcoming cellular barriers for RNA therapeutics. Nat. Biotechnol. 35, 222–229 (2017).

28. M. Grau, E. Wagner, Strategies and mechanisms for endosomal escape of therapeutic nucleic acids. Curr. Opin. Chem. Biol. 81, 102506 (2024).

29. Sydney-Australia iGEM Team, REBolutionaries: Revolutionising Therapeutic Delivery Systems (2024). https://2024.igem.wiki/sydney-australia/.

30. J. K. Polka, P. A. Silver, A tunable protein piston that breaks membranes to release encapsulated cargo. ACS Synth. Biol. 5, 303–311 (2016).

31. J. R. Preer Jr, L. A. Hufnagel, L. B. Preer, Structure and behavior of R bodies from killer paramecia. J. Ultrastruct. Res. 15, 131–143 (1966).

32. J. R. Preer Jr, L. B. Preer, A. Jurand, Kappa and other endosymbionts in Paramecium aurelia. Bacteriol. Rev. 38, 113–163 (1974).

33. F. R. Pond, I. Gibson, J. Lalucat, R. L. Quackenbush, R-body-producing bacteria. Microbiol. Rev. 53, 25–67 (1989).

34. J. A. Kanabrocki, R. L. Quackenbush, F. R. Pond, Organization and expression of genetic determinants for synthesis and assembly of type 51 R bodies. J. Bacteriol. 168, 40–48 (1986).

35. D. P. Heruth, F. R. Pond, J. A. Dilts, R. L. Quackenbush, Characterization of genetic determinants for R body synthesis and assembly in Caedibacter taeniospiralis 47 and 116. J. Bacteriol. 176, 3559–3567 (1994).

36. J. Jeblick, J. Kusch, Sequence, transcription activity, and evolutionary origin of the R-body coding plasmid pKAP298 from the intracellular parasitic bacterium Caedibacter taeniospiralis. J. Mol. Evol. 60, 164–173 (2005).

37. B. Wang, Y.-C. Lin, A. Vasquez-Rifo, J. Jo, A. Price-Whelan, S. T. McDonald, L. M. Brown, C. Sieben, L. E. P. Dietrich, Pseudomonas aeruginosa PA14 produces R-bodies, extendable protein polymers with roles in host colonization and virulence. Nat. Commun. 12, 4613 (2021).

38. K. Date, K. Kikuchi, T. Niwa, H. Kamikubo, S. Masumura, T. T. Pham, K. Okisawa, H. Taguchi, T. Ueno, Assembly-pathway regulation dictates pH-responsive actuation in the R-body protein machinery. bioRxiv [Preprint] (2026). 10.64898/2026.05.21.725848.

39. A. Sanchez-Amat, “R-bodies” in Inclusions in Prokaryotes (Springer-Verlag, Berlin/Heidelberg, 2006), pp. 331–341.

40. L. Dörr, R. Ghosh, M. Schweikert, Bacterial R-bodies with common morphologies and unrolling dynamics are phylogenetically scattered, indicating extensive lateral gene transfer and wide application potential. Appl. Environ. Microbiol., e0086426 (2026).

41. D. King-Roberts, K. Garakani, T. Tao, H.-C. Lin, J. Powell, T. Wu, E. Lee, T. Yang, M. Serebriakova, A. Price-Whelan, V. Cornish, L. Tong, L. Dietrich, *Pseudomonas aeruginosa* R-bodies deliver an ADP deaminase toxin. bioRxiv [Preprint] (2026). 10.64898/2026.10.21.760852.

42. L. Dörr, R. Ghosh, M. Schweikert, Phylogenetic analysis of the bacterial intracellular R-body killer proteins indicates extensive horizontal gene transfer and signature Reb sequence motifs. BMC Genomics 27 (2026).

43. K. Raymann, L.-M. Bobay, T. G. Doak, M. Lynch, S. Gribaldo, A genomic survey of Reb homologs suggests widespread occurrence of R-bodies in proteobacteria. G3 (Bethesda) 3, 505–516 (2013).

44. J. Lalucat, A. Busquets, M. Mulet, R. Riesco, E. García-Valdés, M. Gomila, Genome insights into Hydrogenophaga taeniospiralis and its R-body genetic determinants. Syst. Appl. Microbiol. 48, 126664 (2025).

45. M. Pirritano, N. Zaburannyi, K. Grosser, G. Gasparoni, R. Müller, M. Simon, M. Schrallhammer, Dual-Seq reveals genome and transcriptome of Caedibacter taeniospiralis, obligate endosymbiont of Paramecium. Sci. Rep. 10, 9727 (2020).

46. J.-I. Matsuoka, F. Ishizuna, K. Kurumisawa, K. Morohashi, T. Ogawa, M. Hidaka, K. Saito, T. Ezawa, T. Aono, Stringent expression control of pathogenic R-body production in legume symbiont Azorhizobium caulinodans. MBio 8, e00715–17 (2017).

47. M. Schrallhammer, S. Galati, J. Altenbuchner, M. Schweikert, H.-D. Görtz, G. Petroni, Tracing the role of R-bodies in the killer trait: absence of toxicity of R-body producing recombinant E. coli on paramecia. Eur. J. Protistol. 48, 290–296 (2012).

48. D. W. Brown, P. Wee, P. Bhandari, A. Bukhari, L. Grin, H. Vega, M. Hejazi, D. Sosnowski, J. Ablack, E. K. Clancy, D. Pink, J. Kumar, M. P. Solis Ares, S. Lamb, R. Quevedo, B. Rawal, F. Elian, N. Rana, L. Morales, N. Govindasamy, B. Todd, A. Delmage, S. Gupta, N. McMullen, D. MacKenzie, P. H. Beatty, H. Garcia, M. Parmar, J. Gyoba, C. McAllister, M. Scholz, R. Duncan, A. Raturi, J. D. Lewis, Safe and effective in vivo delivery of DNA and RNA using proteolipid vehicles. Cell 187, 5357–5375.e24 (2024).

49. C. F. Ericson, D. Schaumann, E. R. Toenshoff, P. Afanasyev, M. Pilhofer, Modular engineering of an extracellular contractile injection system for protein delivery to mammalian and bacterial cells. bioRxiv [Preprint] (2026). 10.64898/2026.05.27.728243.

50. J. Kreitz, V. Yang, M. J. Friedrich, J. Pham, R. K. Macrae, F. Zhang, Targeted delivery of diverse biomolecules with engineered bacterial nanosyringes. Nat. Biotechnol. 44, 1121–1125 (2026).

51. J. Kreitz, M. J. Friedrich, A. Guru, B. Lash, M. Saito, R. K. Macrae, F. Zhang, Programmable protein delivery with a bacterial contractile injection system. Nature 616, 357–364 (2023).

52. I. S. Trowbridge, M. B. Omary, Human cell surface glycoprotein related to cell proliferation is the receptor for transferrin. Proc. Natl. Acad. Sci. U. S. A. 78, 3039–3043 (1981).

53. T. R. Daniels, E. Bernabeu, J. A. Rodríguez, S. Patel, M. Kozman, D. A. Chiappetta, E. Holler, J. Y. Ljubimova, G. Helguera, M. L. Penichet, The transferrin receptor and the targeted delivery of therapeutic agents against cancer. Biochim. Biophys. Acta 1820, 291–317 (2012).

54. D. D. Sahtoe, A. Coscia, N. Mustafaoglu, L. M. Miller, D. Olal, I. Vulovic, T.-Y. Yu, I. Goreshnik, Y.-R. Lin, L. Clark, F. Busch, L. Stewart, V. H. Wysocki, D. E. Ingber, J. Abraham, D. Baker, Transferrin receptor targeting by de novo sheet extension. Proc. Natl. Acad. Sci. U. S. A. 118, e2021569118 (2021).

55. A. Dautry-Varsat, A. Ciechanover, H. F. Lodish, pH and the recycling of transferrin during receptor-mediated endocytosis. Proc. Natl. Acad. Sci. U. S. A. 80, 2258–2262 (1983).

56. R. D. Klausner, G. Ashwell, J. van Renswoude, J. B. Harford, K. R. Bridges, Binding of apotransferrin to K562 cells: explanation of the transferrin cycle. Proc. Natl. Acad. Sci. U. S. A. 80, 2263–2266 (1983).

57. P. Ghosh, N. M. Dahms, S. Kornfeld, Mannose 6-phosphate receptors: new twists in the tale. Nat. Rev. Mol. Cell Biol. 4, 202–212 (2003).

58. F. R. Maxfield, T. E. McGraw, Endocytic recycling. Nat. Rev. Mol. Cell Biol. 5, 121–132 (2004).

59. J. Huotari, A. Helenius, Endosome maturation: Endosome maturation. EMBO J. 30, 3481–3500 (2011).

60. L. K. Mahal, K. J. Yarema, C. R. Bertozzi, Engineering chemical reactivity on cell surfaces through oligosaccharide biosynthesis. Science 276, 1125–1128 (1997).

61. L. Wang, A. Brock, B. Herberich, P. G. Schultz, Expanding the genetic code of Escherichia coli. Science 292, 498–500 (2001).

62. C. J. Noren, S. J. Anthony-Cahill, M. C. Griffith, P. G. Schultz, A general method for site-specific incorporation of unnatural amino acids into proteins. Science 244, 182–188 (1989).

63. N. J. Agard, J. A. Prescher, C. R. Bertozzi, A strain-promoted [3 + 2] azide-alkyne cycloaddition for covalent modification of biomolecules in living systems. J. Am. Chem. Soc. 126, 15046–15047 (2004).

64. J. W. Chin, Expanding and reprogramming the genetic code. Nature 550, 53–60 (2017).

65. K. Lang, J. W. Chin, Cellular incorporation of unnatural amino acids and bioorthogonal labeling of proteins. Chem. Rev. 114, 4764–4806 (2014).

66. S. W. Santoro, L. Wang, B. Herberich, D. S. King, P. G. Schultz, An efficient system for the evolution of aminoacyl-tRNA synthetase specificity. Nat. Biotechnol. 20, 1044–1048 (2002).

67. T. S. Young, I. Ahmad, J. A. Yin, P. G. Schultz, An enhanced system for unnatural amino acid mutagenesis in E. coli. J. Mol. Biol. 395, 361–374 (2010).

68. R. J. Blizzard, D. R. Backus, W. Brown, C. G. Bazewicz, Y. Li, R. A. Mehl, Ideal bioorthogonal reactions using A site-specifically encoded tetrazine amino acid. J. Am. Chem. Soc. 137, 10044–10047 (2015).

69. J. L. Seitchik, J. C. Peeler, M. T. Taylor, M. L. Blackman, T. W. Rhoads, R. B. Cooley, C. Refakis, J. M. Fox, R. A. Mehl, Genetically encoded tetrazine amino acid directs rapid site-specific in vivo bioorthogonal ligation with trans-cyclooctenes. J. Am. Chem. Soc. 134, 2898–2901 (2012).

70. A. J. Eddins, A. H. Pung, R. B. Cooley, R. A. Mehl, Tetrazine amino acid encoding for rapid and complete protein bioconjugation. Bio Protoc. 14, e5048 (2024).

71. M. L. Blackman, M. Royzen, J. M. Fox, Tetrazine ligation: fast bioconjugation based on inverse-electron-demand Diels-Alder reactivity. J. Am. Chem. Soc. 130, 13518–13519 (2008).

72. M. T. Taylor, M. L. Blackman, O. Dmitrenko, J. M. Fox, Design and synthesis of highly reactive dienophiles for the tetrazine-trans-cyclooctene ligation. J. Am. Chem. Soc. 133, 9646–9649 (2011).

73. A. Darko, S. Wallace, O. Dmitrenko, M. M. Machovina, R. A. Mehl, J. W. Chin, J. M. Fox, Conformationally strained trans-cyclooctene with improved stability and excellent reactivity in tetrazine ligation. Chem. Sci. 5, 3770–3776 (2014).

74. A. J. Eddins, R. M. Bednar, S. Jana, A. H. Pung, L. Mbengi, K. Meyer, J. J. Perona, R. B. Cooley, P. A. Karplus, R. A. Mehl, Truncation-free genetic code expansion with tetrazine amino acids for quantitative protein ligations. Bioconjug. Chem. 34, 2243–2254 (2023).

75. H. S. Jang, S. Jana, R. J. Blizzard, J. C. Meeuwsen, R. A. Mehl, Access to faster eukaryotic cell labeling with encoded tetrazine amino acids. J. Am. Chem. Soc. 142, 7245–7249 (2020).

76. C. Fawcett, J. Watson, S. Richards, A. E. Doherty, H. Seki, E. A. Love, C. H. Coles, D. M. Coe, C. Jamieson, Comparative study of click handle stability in common ligation conditions. Bioconjug. Chem. 36, 1054–1065 (2025).

77. P. Arranz-Gibert, K. Vanderschuren, A. Haimovich, A. Halder, K. Gupta, J. Rinehart, F. J. Isaacs, Chemoselective restoration of para-azido-phenylalanine at multiple sites in proteins. Cell Chem. Biol. 29, 1046–1052.e4 (2022).

78. N. K. Devaraj, R. Weissleder, S. A. Hilderbrand, Tetrazine-based cycloadditions: application to pretargeted live cell imaging. Bioconjug. Chem. 19, 2297–2299 (2008).

79. B. L. Oliveira, Z. Guo, G. J. L. Bernardes, Inverse electron demand Diels-Alder reactions in chemical biology. Chem. Soc. Rev. 46, 4895–4950 (2017).

80. J. W. Chin, S. W. Santoro, A. B. Martin, D. S. King, L. Wang, P. G. Schultz, Addition of p-azido-L-phenylalanine to the genetic code of Escherichia coli. J. Am. Chem. Soc. 124, 9026–9027 (2002).

81. B. Huang, M. Abedi, G. Ahn, B. Coventry, I. Sappington, C. Tang, R. Wang, T. Schlichthaerle, J. Z. Zhang, Y. Wang, I. Goreshnik, C. W. Chiu, A. Chazin-Gray, S. Chan, S. Gerben, A. Murray, S. Wang, J. O’Neill, L. Yi, R. Yeh, A. Misquith, A. Wolf, L. M. Tomasovic, D. I. Piraner, M. J. Duran Gonzalez, N. R. Bennett, P. Venkatesh, M. Ahlrichs, C. Dobbins, W. Yang, X. Wang, D. D. Sahtoe, D. Vafeados, R. Mout, S. Shivaei, L. Cao, L. Carter, L. Stewart, J. B. Spangler, K. T. Roybal, P. Greisen Jr, X. Li, G. J. L. Bernardes, C. R. Bertozzi, D. Baker, Designed endocytosis-inducing proteins degrade targets and amplify signals. Nature 638, 796–804 (2025).

82. X. Ning, J. Guo, M. A. Wolfert, G.-J. Boons, Visualizing metabolically labeled glycoconjugates of living cells by copper-free and fast Huisgen cycloadditions. Angew. Chem. Weinheim Bergstr. Ger. 120, 2285–2287 (2008).

83. M. F. Debets, S. S. van Berkel, S. Schoffelen, F. P. J. T. Rutjes, J. C. M. van Hest, F. L. van Delft, Aza-dibenzocyclooctynes for fast and efficient enzyme PEGylation via copper-free (3+2) cycloaddition. Chem. Commun. (Camb.) 46, 97–99 (2010).

84. J. C. Jewett, E. M. Sletten, C. R. Bertozzi, Rapid Cu-free click chemistry with readily synthesized biarylazacyclooctynones. J. Am. Chem. Soc. 132, 3688–3690 (2010).

85. S. Mourdikoudis Biophysics Group, Department of Physics and Astronomy, University College London, London, WC1E 6BT, UK., R. M. Pallares, N. T. K. Thanh, Characterization techniques for nanoparticles: comparison and complementarity upon studying nanoparticle properties. Nanoscale 10, 12871–12934 (2018).

86. J. Vogelsang, R. Kasper, C. Steinhauer, B. Person, M. Heilemann, M. Sauer, P. Tinnefeld, A reducing and oxidizing system minimizes photobleaching and blinking of fluorescent dyes. Angew. Chem. Int. Ed. 47, 5465–5469 (2008).

87. R. Kasper, B. Harke, C. Forthmann, P. Tinnefeld, S. W. Hell, M. Sauer, Single-molecule STED microscopy with photostable organic fluorophores. Small 6, 1379–1384 (2010).

88. T. Cordes, A. Maiser, C. Steinhauer, L. Schermelleh, P. Tinnefeld, Mechanisms and advancement of antifading agents for fluorescence microscopy and single-molecule spectroscopy. Phys. Chem. Chem. Phys. 13, 6699–6709 (2011).

89. S. Reitsma, D. W. Slaaf, H. Vink, M. A. M. J. van Zandvoort, M. G. A. oude Egbrink, The endothelial glycocalyx: composition, functions, and visualization. Pflugers Arch. 454, 345–359 (2007).

90. S. Weinbaum, J. M. Tarbell, E. R. Damiano, The structure and function of the endothelial glycocalyx layer. Annu. Rev. Biomed. Eng. 9, 121–167 (2007).

91. E. H. Eylar, M. A. Madoff, O. V. Brody, J. L. Oncley, The contribution of sialic acid to the surface charge of the erythrocyte. J. Biol. Chem. 237, 1992–2000 (1962).

92. K. A. Mislick, J. D. Baldeschwieler, Evidence for the role of proteoglycans in cation-mediated gene transfer. Proc. Natl. Acad. Sci. U. S. A. 93, 12349–12354 (1996).

93. J. E. Whitaker, R. P. Haugland, F. G. Prendergast, Spectral and photophysical studies of benzo[c]xanthene dyes: dual emission pH sensors. Anal. Biochem. 194, 330–344 (1991).

94. K. J. Buckler, R. D. Vaughan-Jones, Application of a new pH-sensitive fluoroprobe (carboxy-SNARF-1) for intracellular pH measurement in small, isolated cells. Pflugers Arch. 417, 234–239 (1990).

95. N. D. Donahue, H. Acar, S. Wilhelm, Concepts of nanoparticle cellular uptake, intracellular trafficking, and kinetics in nanomedicine. Adv. Drug Deliv. Rev. 143, 68–96 (2019).

96. G. Sahay, D. Y. Alakhova, A. V. Kabanov, Endocytosis of nanomedicines. J. Control. Release 145, 182–195 (2010).

97. J. P. Gorvel, P. Chavrier, M. Zerial, J. Gruenberg, Rab5 controls early endosome fusion in vitro. Cell 64, 915–925 (1991).

98. P. Chavrier, R. G. Parton, H. P. Hauri, K. Simons, M. Zerial, Localization of low molecular weight GTP binding proteins to exocytic and endocytic compartments. Cell 62, 317–329 (1990).

99. C. Bucci, P. Thomsen, P. Nicoziani, J. McCarthy, B. van Deurs, Rab7: a key to lysosome biogenesis. Mol. Biol. Cell 11, 467–480 (2000).

100. M. Zerial, H. McBride, Rab proteins as membrane organizers. Nat. Rev. Mol. Cell Biol. 2, 107–117 (2001).

101. J. W. Chen, T. L. Murphy, M. C. Willingham, I. Pastan, J. T. August, Identification of two lysosomal membrane glycoproteins. J. Cell Biol. 101, 85–95 (1985).

102. E.-L. Eskelinen, Roles of LAMP-1 and LAMP-2 in lysosome biogenesis and autophagy. Mol. Aspects Med. 27, 495–502 (2006).

103. N. A. Bright, L. J. Davis, J. P. Luzio, Endolysosomes are the principal intracellular sites of acid hydrolase activity. Curr. Biol. 26, 2233–2245 (2016).

104. J. Rink, E. Ghigo, Y. Kalaidzidis, M. Zerial, Rab conversion as a mechanism of progression from early to late endosomes. Cell 122, 735–749 (2005).

105. J. P. Luzio, P. R. Pryor, N. A. Bright, Lysosomes: fusion and function. Nat. Rev. Mol. Cell Biol. 8, 622–632 (2007).

106. R. F. Murphy, S. Powers, C. R. Cantor, Endosome pH measured in single cells by dual fluorescence flow cytometry: rapid acidification of insulin to pH 6. J. Cell Biol. 98, 1757–1762 (1984).

107. M. P. Hall, J. Unch, B. F. Binkowski, M. P. Valley, B. L. Butler, M. G. Wood, P. Otto, K. Zimmerman, G. Vidugiris, T. Machleidt, M. B. Robers, H. A. Benink, C. T. Eggers, M. R. Slater, P. L. Meisenheimer, D. H. Klaubert, F. Fan, L. P. Encell, K. V. Wood, Engineered luciferase reporter from a deep sea shrimp utilizing a novel imidazopyrazinone substrate. ACS Chem. Biol. 7, 1848–1857 (2012).

108. A. S. Dixon, M. K. Schwinn, M. P. Hall, K. Zimmerman, P. Otto, T. H. Lubben, B. L. Butler, B. F. Binkowski, T. Machleidt, T. A. Kirkland, M. G. Wood, C. T. Eggers, L. P. Encell, K. V. Wood, NanoLuc complementation reporter optimized for accurate measurement of protein interactions in cells. ACS Chem. Biol. 11, 400–408 (2016).

109. M. K. Schwinn, T. Machleidt, K. Zimmerman, C. T. Eggers, A. S. Dixon, R. Hurst, M. P. Hall, L. P. Encell, B. F. Binkowski, K. V. Wood, CRISPR-mediated tagging of endogenous proteins with a luminescent peptide. ACS Chem. Biol. 13, 467–474 (2018).

110. M. K. Schwinn, L. S. Steffen, K. Zimmerman, K. V. Wood, T. Machleidt, A simple and scalable strategy for analysis of endogenous protein dynamics. Sci. Rep. 10, 8953 (2020).

111. S. L. Y. Teo, J. J. Rennick, D. Yuen, H. Al-Wassiti, A. P. R. Johnston, C. W. Pouton, Unravelling cytosolic delivery of cell penetrating peptides with a quantitative endosomal escape assay. Nat. Commun. 12, 3721 (2021).

112. S. Okano, Y. Kawaguchi, K. Kawano, H. Hirose, M. Imanishi, S. Futaki, Split luciferase-based estimation of cytosolic cargo concentration delivered intracellularly via attenuated cationic amphiphilic lytic peptides. Bioorg. Med. Chem. Lett. 72, 128875 (2022).

113. U. Nayanathara, F. Yang, C. Zhang, Y. Wang, B. Rossi Herling, S. A. Smith, M. A. Beach, A. P. R. Johnston, G. K. Such, Unravelling the endosomal escape of pH-responsive nanoparticles using the split luciferase endosomal escape quantification assay. Biomater. Sci. 13, 1335–1346 (2025).

114. M. Somiya, S. Kuroda, Real-time luminescence assay for cytoplasmic cargo delivery of extracellular vesicles. Anal. Chem. 93, 5612–5620 (2021).

115. H. M. Salis, E. A. Mirsky, C. A. Voigt, Automated design of synthetic ribosome binding sites to control protein expression. Nat. Biotechnol. 27, 946–950 (2009).

116. A. Espah Borujeni, A. S. Channarasappa, H. M. Salis, Translation rate is controlled by coupled trade-offs between site accessibility, selective RNA unfolding and sliding at upstream standby sites. Nucleic Acids Res. 42, 2646–2659 (2014).

117. A. J. Bochel, C. Williams, A. J. McCoy, H.-J. Hoppe, A. J. Winter, R. D. Nicholls, K. Harlos, E. Y. Jones, I. Berger, A. B. Hassan, M. P. Crump, Structure of the human cation-independent mannose 6-phosphate/IGF2 receptor domains 7-11 uncovers the mannose 6-phosphate binding site of domain 9. Structure 28, 1300–1312.e5 (2020).

118. C. Wang, J. E. Curtis, M. D. Minden, E. A. McCulloch, Expression of a retinoic acid receptor gene in myeloid leukemia cells. Leukemia 3, 264–269 (1989).

119. E. Tiacci, A. Spanhol-Rosseto, M. P. Martelli, L. Pasqualucci, H. Quentmeier, V. Grossmann, H. G. Drexler, B. Falini, The NPM1 wild-type OCI-AML2 and the NPM1-mutated OCI-AML3 cell lines carry DNMT3A mutations. Leukemia 26, 554–557 (2012).

120. W. F. Scherer, J. T. Syverton, G. O. Gey, Studies on the propagation in vitro of poliomyelitis viruses. IV. Viral multiplication in a stable strain of human malignant epithelial cells (strain HeLa) derived from an epidermoid carcinoma of the cervix. J. Exp. Med. 97, 695–710 (1953).

121. P. Ralph, I. Nakoinz, Phagocytosis and cytolysis by a macrophage tumour and its cloned cell line. Nature 257, 393–394 (1975).

122. J. A. Swanson, Shaping cups into phagosomes and macropinosomes. Nat. Rev. Mol. Cell Biol. 9, 639–649 (2008).

123. M. C. Kerr, R. D. Teasdale, Defining macropinocytosis. Traffic 10, 364–371 (2009).

124. C. Commisso, S. M. Davidson, R. G. Soydaner-Azeloglu, S. J. Parker, J. J. Kamphorst, S. Hackett, E. Grabocka, M. Nofal, J. A. Drebin, C. B. Thompson, J. D. Rabinowitz, C. M. Metallo, M. G. Vander Heiden, D. Bar-Sagi, Macropinocytosis of protein is an amino acid supply route in Ras-transformed cells. Nature 497, 633–637 (2013).

125. A. C. Reis, H. M. Salis, An automated model test system for systematic development and improvement of gene expression models. ACS Synth. Biol. 9, 3145–3156 (2020).

126. I. Mellman, Acidification of the Endocytic and Exocytic Pathways. Annu. Rev. Biochem. 55, 663–700 (1986).

127. S. Ohkuma, B. Poole, Fluorescence probe measurement of the intralysosomal pH in living cells and the perturbation of pH by various agents. Proc. Natl. Acad. Sci. U. S. A. 75, 3327–3331 (1978).

128. M. Hao, F. R. Maxfield, Characterization of rapid membrane internalization and recycling. J. Biol. Chem. 275, 15279–15286 (2000).

129. B. Sönnichsen, S. De Renzis, E. Nielsen, J. Rietdorf, M. Zerial, Distinct membrane domains on endosomes in the recycling pathway visualized by multicolor imaging of Rab4, Rab5, and Rab11. J. Cell Biol. 149, 901–914 (2000).

130. K. Danias, V. Alexandra Bjerregaard, M. Jäättelä, Sensitive detection of lysosomal membrane permeabilization using the galectin puncta assay. Methods Cell Biol. 209, 27–40 (2026).

131. K. V. Kilchrist, S. C. Dimobi, M. A. Jackson, B. C. Evans, T. A. Werfel, E. A. Dailing, S. K. Bedingfield, I. B. Kelly, C. L. Duvall, Gal8 visualization of endosome disruption predicts carrier-mediated biologic drug intracellular bioavailability. ACS Nano 13, 1136–1152 (2019).

132. T. L. M. Thurston, M. P. Wandel, N. von Muhlinen, A. Foeglein, F. Randow, Galectin 8 targets damaged vesicles for autophagy to defend cells against bacterial invasion. Nature 482, 414–418 (2012).

133. I. Paz, M. Sachse, N. Dupont, J. Mounier, C. Cederfur, J. Enninga, H. Leffler, F. Poirier, M.-C. Prevost, F. Lafont, P. Sansonetti, Galectin-3, a marker for vacuole lysis by invasive pathogens. Cell. Microbiol. 12, 530–544 (2010).

134. E. M. Sletten, C. R. Bertozzi, Bioorthogonal chemistry: fishing for selectivity in a sea of functionality. Angew. Chem. Int. Ed. 48, 6974–6998 (2009).

135. N. K. Devaraj, The future of bioorthogonal chemistry. ACS Cent. Sci. 4, 952–959 (2018).

136. E. Strable, D. E. Prasuhn Jr, A. K. Udit, S. Brown, A. J. Link, J. T. Ngo, G. Lander, J. Quispe, C. S. Potter, B. Carragher, D. A. Tirrell, M. G. Finn, Unnatural amino acid incorporation into virus-like particles. Bioconjug. Chem. 19, 866–875 (2008).

137. J. A. Shadish, C. A. DeForest, Site-selective protein modification: From functionalized proteins to functional biomaterials. Matter 2, 50–77 (2020).

138. A. Sachdeva, K. Wang, T. Elliott, J. W. Chin, Concerted, rapid, quantitative, and site-specific dual labeling of proteins. J. Am. Chem. Soc. 136, 7785–7788 (2014).

139. I. Nikić, T. Plass, O. Schraidt, J. Szymański, J. A. G. Briggs, C. Schultz, E. A. Lemke, Minimal tags for rapid dual-color live-cell labeling and super-resolution microscopy. Angew. Chem. Int. Ed. 53, 2245–2249 (2014).

140. A. Ryan, O. Shade, A. Bardhan, A. Bartnik, A. Deiters, Quantitative analysis and optimization of site-specific protein bioconjugation in mammalian cells. Bioconjug. Chem. 33, 2361–2369 (2022).

141. Y. Wang, J. Zhang, B. Han, L. Tan, W. Cai, Y. Li, Y. Su, Y. Yu, X. Wang, X. Duan, H. Wang, X. Shi, J. Wang, X. Yang, T. Liu, Noncanonical amino acids as doubly bio-orthogonal handles for one-pot preparation of protein multiconjugates. Nat. Commun. 14, 974 (2023).

142. T. Plass, S. Milles, C. Koehler, J. Szymański, R. Mueller, M. Wießler, C. Schultz, E. A. Lemke, Amino acids for Diels-alder reactions in living cells. Angew. Chem. Weinheim Bergstr. Ger. 124, 4242–4246 (2012).

143. A. F. L. Schneider, M. Kithil, M. C. Cardoso, M. Lehmann, C. P. R. Hackenberger, Cellular uptake of large biomolecules enabled by cell-surface-reactive cell-penetrating peptide additives. Nat. Chem. 13, 530–539 (2021).

144. F. Eweje, V. Ibrahim, A. Shajii, M. L. Walsh, K. Ahmad, A. Alrefai, D. Miyasato, J. R. Davis, H. Ham, K. Li, M. Roehrl, C. A. Haller, D. R. Liu, J. Chen, E. L. Chaikof, Self-assembling protein nanoparticles for cytosolic delivery of nucleic acids and proteins. Nat. Biotechnol. 44, 602–615 (2026).

145. S. C. Harrison, Viral membrane fusion. Nat. Struct. Mol. Biol. 15, 690–698 (2008).

146. S. Roche, F. A. Rey, Y. Gaudin, S. Bressanelli, Structure of the prefusion form of the vesicular stomatitis virus glycoprotein G. Science 315, 843–848 (2007).

147. X. Liang, D. Gupta, J. Xie, E. Van Wonterghem, L. Van Hoecke, J. Hean, Z. Niu, M. Ghaeidamini, O. P. B. Wiklander, W. Zheng, R. J. Wiklander, R. He, D. R. Mamand, J. Bost, G. Zhou, H. Zhou, S. Roudi, H. Y. Estupiñán, J. Rädler, A. M. Zickler, A. Görgens, V. W. Q. Hou, R. Slovak, D. W. Hagey, O. G. de Jong, A. G. Uy, Y. Zong, I. Mäger, C. M. Perez, T. C. Roberts, D. Carter, P. Vader, E. K. Esbjörner, A. de Fougerolles, M. J. A. Wood, R. E. Vandenbroucke, J. Z. Nordin, S. El Andaloussi, Engineering of extracellular vesicles for efficient intracellular delivery of multimodal therapeutics including genome editors. Nat. Commun. 16, 4028 (2025).

148. S. Banskota, A. Raguram, S. Suh, S. W. Du, J. R. Davis, E. H. Choi, X. Wang, S. C. Nielsen, G. A. Newby, P. B. Randolph, M. J. Osborn, K. Musunuru, K. Palczewski, D. R. Liu, Engineered virus-like particles for efficient in vivo delivery of therapeutic proteins. Cell 185, 250–265.e16 (2022).

149. J. E. Weldon, I. Pastan, A guide to taming a toxin--recombinant immunotoxins constructed from Pseudomonas exotoxin A for the treatment of cancer: Cancer therapy based on Pseudomonas exotoxin A. FEBS J. 278, 4683–4700 (2011).

150. J. R. Murphy, Mechanism of diphtheria toxin catalytic domain delivery to the eukaryotic cell cytosol and the cellular factors that directly participate in the process. Toxins (Basel) 3, 294–308 (2011).

151. M. Xu, Y. Qi, G. Liu, Y. Song, X. Jiang, B. Du, Size-dependent in vivo transport of nanoparticles: Implications for delivery, targeting, and clearance. ACS Nano 17, 20825–20849 (2023).

152. K. C. Gatter, G. Brown, I. S. Trowbridge, R. E. Woolston, D. Y. Mason, Transferrin receptors in human tissues: their distribution and possible clinical relevance. J. Clin. Pathol. 36, 539–545 (1983).

153. N. M. Dahms, L. J. Olson, J.-J. P. Kim, Strategies for carbohydrate recognition by the mannose 6-phosphate receptors. Glycobiology 18, 664–678 (2008).

154. J. H. LeBowitz, J. H. Grubb, J. A. Maga, D. H. Schmiel, C. Vogler, W. S. Sly, Glycosylation-independent targeting enhances enzyme delivery to lysosomes and decreases storage in mucopolysaccharidosis type VII mice. Proc. Natl. Acad. Sci. U. S. A. 101, 3083–3088 (2004).

155. P. V. Candelaria, L. S. Leoh, M. L. Penichet, T. R. Daniels-Wells, Antibodies targeting the transferrin receptor 1 (TfR1) as direct anti-cancer agents. Front. Immunol. 12, 607692 (2021).

156. X. Xu, Strategies of AAV capsid engineering for targeted delivery to brain, muscle, and retina. Front. Mol. Biosci. 12, 1750807 (2025).

157. M. Tabebordbar, K. A. Lagerborg, A. Stanton, E. M. King, S. Ye, L. Tellez, A. Krunnfusz, S. Tavakoli, J. J. Widrick, K. A. Messemer, E. C. Troiano, B. Moghadaszadeh, B. L. Peacker, K. A. Leacock, N. Horwitz, A. H. Beggs, A. J. Wagers, P. C. Sabeti, Directed evolution of a family of AAV capsid variants enabling potent muscle-directed gene delivery across species. Cell 184, 4919–4938.e22 (2021).

158. Q. Huang, K. Y. Chan, J. Wu, N. R. Botticello-Romero, Q. Zheng, S. Lou, C. Keyes, A. Svanbergsson, J. Johnston, A. Mills, C.-Y. Lin, P. P. Brauer, G. Clouse, S. Pacouret, J. W. Harvey, T. Beddow, J. K. Hurley, I. G. Tobey, M. Powell, A. T. Chen, A. J. Barry, F.-E. Eid, Y. A. Chan, B. E. Deverman, An AAV capsid reprogrammed to bind human transferrin receptor mediates brain-wide gene delivery. Science 384, 1220–1227 (2024).

159. Y. Pan, Y. Zhong, H. Chen, Y. Zhang, Z. Dai, J. Chen, K. Tan, X. Chen, D. Qiu, L. Sheng, X. Tan, Y. Fan, Y. Bu, Z. Zhou, Z. Yang, R. Duan, M. Guan, G. Gao, H. Li, Engineering novel AAV capsids by broadly attenuated and subsequent muscle-specific tropism in mice and NHPs. Mol Ther Adv 34, 201725 (2026).

